# Swapping short-tail fiber tips across *Pseudomonas aeruginosa* bacteriophages retains therapeutic efficacy

**DOI:** 10.64898/2026.12.05.771594

**Authors:** Solène Ecomard, Leandro F. Estrozi, Laura Terracol, Camille Sivelle, Luis Tanoeiro, Mathieu de Jode, Nicolas Dufour, Laurent Debarbieux

## Abstract

Bacteriophage (phage) therapy offers promise against multidrug-resistant bacteria, yet the molecular determinants of phage efficacy *in vivo* remain poorly defined. In contractile-tailed phages, adsorption proceeds in two-step: long-tail fibers mediate reversible binding then short-tail fibers (STFs) drive irreversible attachment. Whether adsorption kinetics predict therapeutic outcome remains untested. We engineered two *Pseudomonas aeruginosa* phages from distinct genera (*Pakpunavirus* PAK_P4 and *Nankokuvirus* CHA_P1) by swapping STF tips. Introducing the PAK_P4 STF tip into CHA_P1 altered its adsorption, whereas the reciprocal swap did not affect PAK_P4, revealing an asymmetric contribution of STF tip identity. Critically, enhanced adsorption of recombinant CHA_P1 to its non-cognate host showed no improved efficacy against pneumonia. Remarkably, both parental and recombinant CHA_P1 rescued infected mice despite failing to lyse the target strain in liquid culture. Our findings highlight the disconnect between *in vitro* adsorption metrics and *in vivo* efficacy, challenging current phage selection criteria for clinical applications.

**Significance statement:** Antibiotic resistance has renewed interest in phage therapy, yet candidate phages are still selected through *in vitro* assays. We exchanged the receptor-binding tips of short tail fibers— the structures anchoring phages to bacteria—between two distantly related *Pseudomonas aeruginosa* phages, showing these modules can be swapped. Although the engineered phage adsorbed far more rapidly to a new host and lysed it more effectively *in vitro*, this gain provided no therapeutic benefit in a mouse model of pneumonia. Strikingly, phages that barely lysed bacteria in liquid culture still rescued infected mice. Our findings establish short-tail-fiber tips as tractable engineering modules and reveal a critical disconnect between *in vitro* adsorption and *in vivo* efficacy, challenging current phage selection criteria for clinical applications.

## Introduction

Infections by multidrug resistant bacteria, such as the Gram-negative bacterium *Pseudomonas aeruginosa*, are increasingly difficult to treat and require novel therapeutic approaches (Qin *et al*, 2022; Bentzmann & Plésiat, 2011; Azam & Khan, 2019). Bacteriophages (phages), viruses infecting bacteria, represent a solution supported by numerous successful compassionate treatments (Waters *et al*, 2017; Pirnay *et al*, 2024). However, molecular mechanisms involved in interactions between pathogenic bacteria and therapeutic phages remain under characterized. For example, the cryo-EM analysis of viral particles of two *P. aeruginosa* phages belonging to the *Pbunavirus* genus, E217 and Pa193, was recently reported (Iglesias *et al*, 2024; Li *et al*, 2023), however no such analysis was available at the onset of this study for *P. aeruginosa* phages belonging to two other viral genera, *Pakpunavirinae* and *Nankokuvirinae* (Evseev *et al*, 2024) that include a large number of sequenced *P. aeruginosa* phages. Moreover, several *P. aeruginosa* phages belonging to the two latter genera have been used in clinics, such as LPS-5 (NCT04684641) and some others detected in the therapeutic Pyophage cocktail from the Eliava Institute (Chan *et al*, 2025; McCallin *et al*, 2018).

*P. aeruginosa* phages of *Pakpunavirinae* and *Nankokuvirinae* genera (belonging to the *Vandenendeviridae* family) present a myovirus morphology with a contractile tail (Henry *et al*, 2015). Myoviruses similar to model phage T4 are hypothesized to interact with their bacterial receptor through a similar organization involving long-tail fibers (LTFs) and short-tail fibers (STFs). The LTFs of phage T4 bind reversibly to either the primary receptor outer membrane protein OmpC or the lipopolysaccharide (LPS), while STFs bind irreversibly to the lipid-A-Kdo region of the LPS core, which acts as the terminal receptor (Hyman & Abedon, 2010; Rakhuba *et al*, 2010; Mourosi *et al*, 2022; Dunne *et al*, 2018; Leprince & Mahillon, 2023). T4 LTFs are made of four polypeptides (Gp34, Gp35, Gp36 and Gp37) among which Gp37 (1026 amino acids) forms a trimer, a relatively common organization in tailed phages (Zalewska *et al*, 2025; Garcia-Doval & van Raaij, 2012), which crystal structure revealed its folding in several domains (Hyman & van Raaij, 2018). Some of these domains are highly conserved across T4-related phages, while others are more variable (Hyman & van Raaij, 2018). In particular, the receptor binding tip located on the C-terminal part of Gp37, the distal fiber subunit, includes determinants involved in host recognition (Mourosi *et al*, 2022). While the relationship between the LTFs tip and host range is documented, the role of STFs tip remains under characterized except in the study reporting the BASEL collection of *Escherichia coli* phages, in which phage adsorption to different part of the LPS was associated to the sequence of STFs (Maffei *et al*, 2021).

Advances in the genetic manipulation of virulent phages provide opportunities to investigate the structure-function relationships for tail fibers in non-model phages (Jiang *et al*, 2022; Wang *et al*, 2024; Kakkar *et al*, 2024; Peng *et al*, 2025). We previously characterized two virulent *P. aeruginosa* phages, the *Pakpunavirus* phage PAK_P4 (93 kb) isolated using strain PAK (Henry *et al*, 2013) and the *Nankokuvirus* phage CHA_P1 (88 kb) isolated using strain CHA (Toussaint *et al*, 1993; Henry *et al*, 2013). Both display similar myovirus morphotypes, while their genome content is distantly related (83.5% identity) (Henry *et al*, 2015). These phages are efficiently rescuing mice with *P. aeruginosa* acute pneumonia (Henry *et al*, 2013). Here, we interrogated the role of STFs tip in both infection parameters and *in vivo* efficacy. Using *in silico* structural predictions and comparative modeling, we located the receptor binding tip subunits of STFs and built two recombinant phages on which these tips were swapped. We found that both recombinant phages retained their ability to bind and infect their cognate hosts, with only recombinant CHA_P1 phage displaying a moderate gain of function in infecting its non-cognate host. Despite the inability of phage CHA_P1 to lyse strain PAK in broth at a phage:bacteria ratio of 1:100, both parental and recombinant phages fully rescued infected mice using the same ratio. We show that the STFs tips of these *Pakpunavirus* and *Nankokuvirus* phages are involved in adsorption and can be engineered without affecting their *in vivo* efficacy.

## Results

### Infection characteristics of *P. aeruginosa* therapeutic phages PAK_P4 and CHA_P1 are similar

At the onset of this study, genomes of phages PAK_P4 and CHA_P1, initially annotated respectively in 2016 and in 2013, were re-analyzed using *Pharokka* (**Fig. 1A,B**) (Bouras *et al*, 2022). Most of the predicted ORFs (118/173 ORFs for PAK_P4 and 118/162 ORFs for CHA_P1) remained annotated as hypothetical proteins (unknown functions), despite a 10-fold increase in the number of phage genomes belonging to the *Vandenendeviridae* family (from 11 in 1/2014 (Henry *et al*, 2015) to 117 accessed from Genbank in 2/2026). Following this re-annotation the proportion of genes with unknown functions decreased from 86% to 68% for PAK_P4 and from 93% to 72% for CHA_P1. Updated synteny map of the two phage genomes confirmed their similar organization in clusters of functions, with genes encoding structural proteins displaying the highest amino acid identity (**Fig. 1C**).

**Figure 1.**
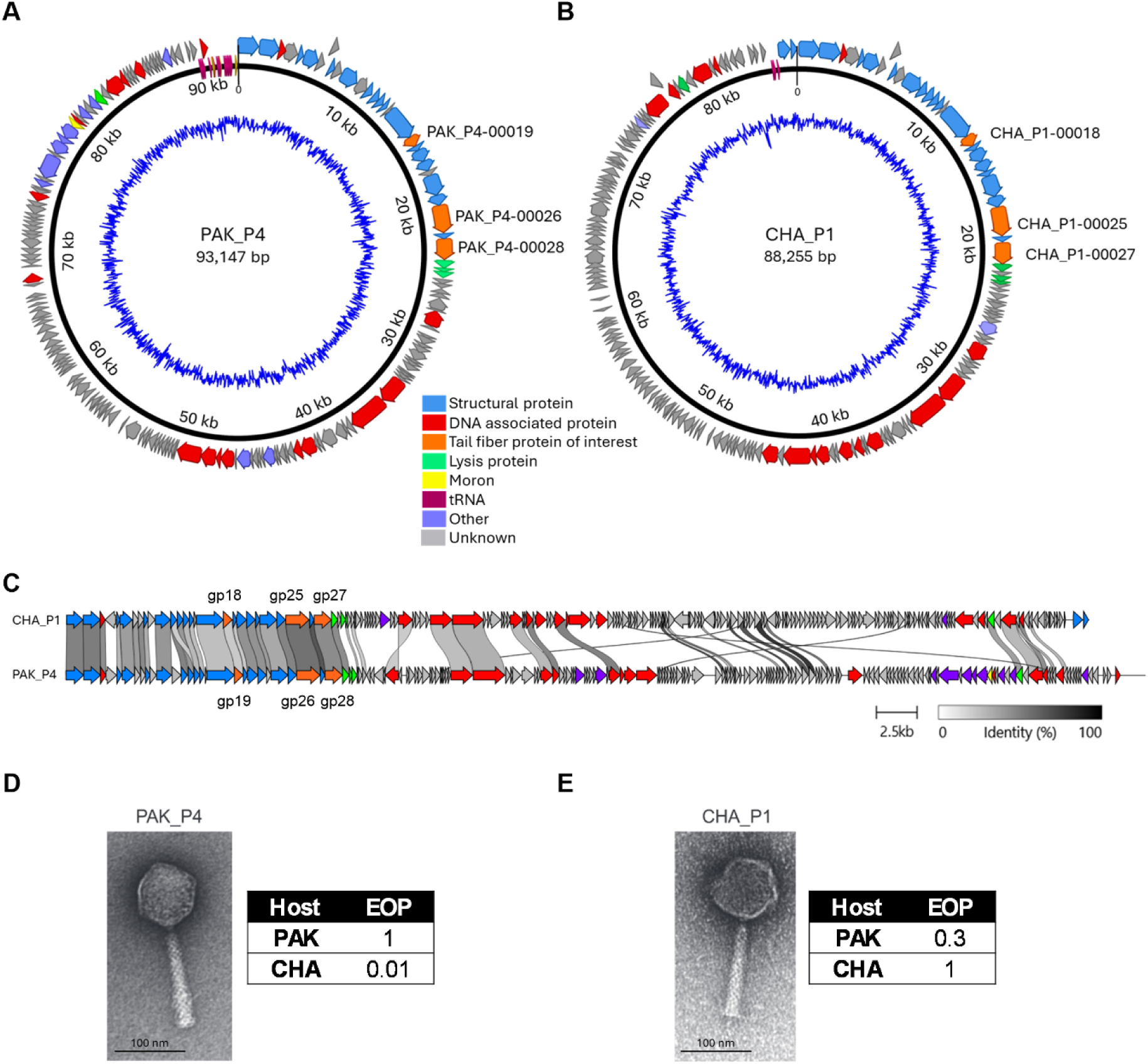
Genomic map and comparison of phages PAK_P4 and CHA_P1 **A**. Genetic organization of predicted ORFs of phage PAK_P4. **B.** Genetic organization of predicted ORFs of phage CHA_P1. In panels **A** and **B**, outside arrows are color-coded by function (the most outside arrows correspond to overlapping ORFs), with tRNAs genes (dark red arrows) located on the inner black circle. GC content is reported on the inner blue circle. The name and location of ORFs annotated as putative tail fibers are highlighted in orange. **C.** Synteny map of the genomes of phage PAK_P4 and CHA_P1 with identity indicated by a graded scale of grey. **D,E**. Electron microscopy images of phage PAK_P4 (**D**) and CHA_P1 (**E**) together with respective EOP values on strains PAK and CHA.

The infectivity of phages PAK_P4 and CHA_P1 on their cognate hosts (strains PAK and CHA, respectively) and non-cognate hosts (strains CHA and PAK) was determined by efficiency of plating (EOP). Phage PAK_P4 exhibited a lower efficacy on strain CHA (EOP of 0.01) than phage CHA_P1 on strain PAK (EOP of 0.3), in agreement with previous findings (**Fig. 1D,E**) (Henry *et al*, 2013). Next, the growth and eventual lysis of bacteria by phages over time in liquid medium was measured by recording OD at 600 nm for 15 hours. On their cognate hosts, both phages efficiently lysed bacteria when mixed at an initial phage:bacterium ratio of 1:10,000 (**Fig. 2A,B**). In the same condition, neither phage PAK_P4 nor CHA_P1 efficiently lysed their non-cognate hosts (**Fig. 2C,D**). However, at a higher phage:bacterium ratio (1:100), phage CHA_P1 slightly reduced the growth of its non-cognate host strain PAK, while strain CHA remained unaffected by phage PAK_P4 (**Fig. 2C,D**). The Phage Score, derived from area under the curves analyses, reflected the above description (**Table S1**) (Konopacki *et al*, 2020). Concerning the receptor binding protein, we knew that phage JG004 and LPS-5, which are closely related to PAK_P4, requires LPS for infecting their host strain PAO1 (Garbe *et al*, 2011; Müller *et al*, 2026). Using a mutant derivative of strain PAK (strain LMD1334) carrying a non sens point mutation in *galU*, a gene required to synthesize outer core and O-antigen parts of the LPS, we tested and confirmed that an intact LPS biosynthetic pathway is necessary for phages PAK_P4 and CHA_P1 to infect strain PAK (**Fig. S1)**.

**Figure 2.**
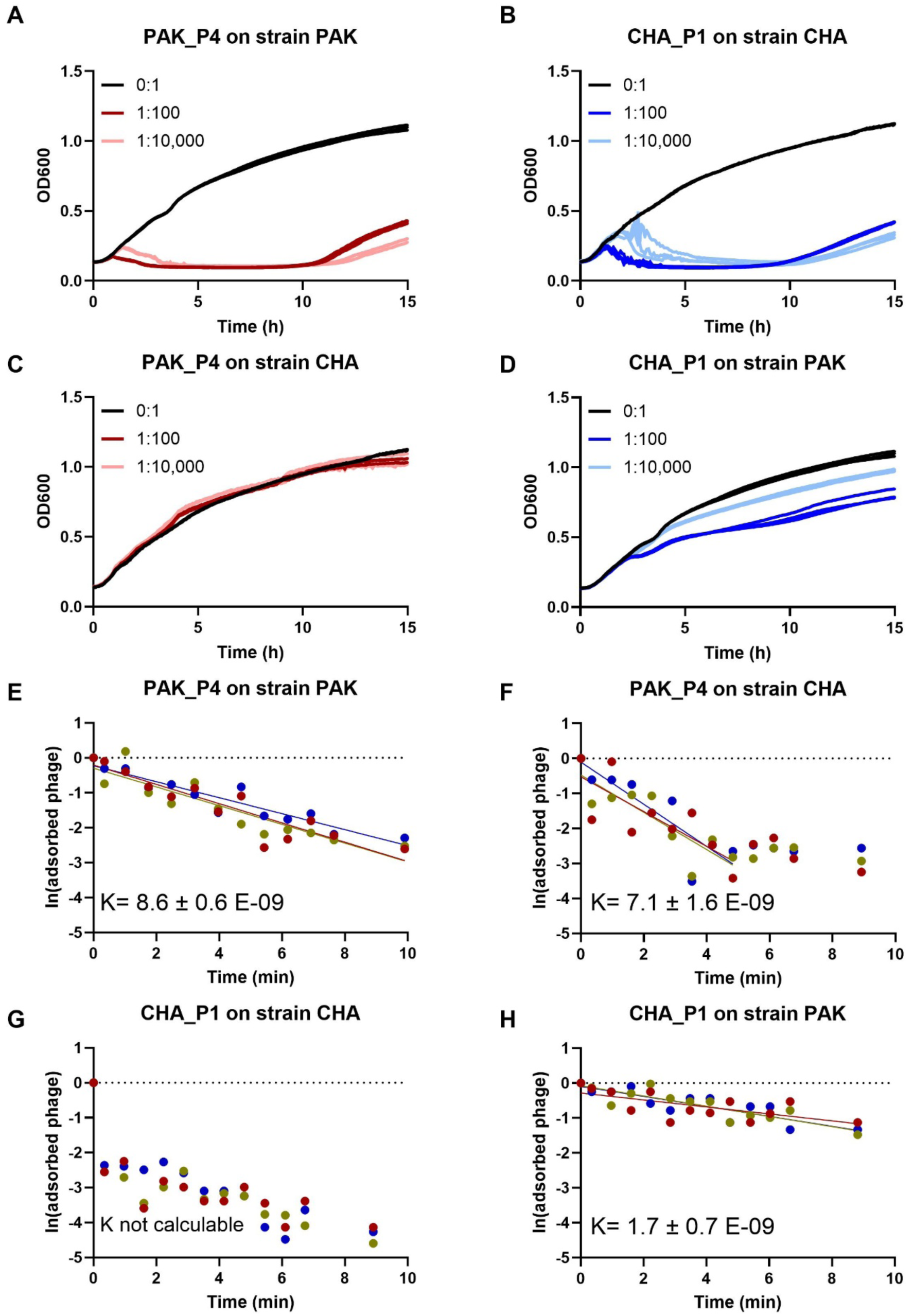
Lysis kinetics and adsorption assays of phages PAK_P4 and CHA_P1 **A-D**. Bacteria (strain PAK or CHA) growth was recorded over time in absence (black) or in presence of phages (red, phage PAK_P4; blue, phage CHA_P1) at indicated phage:bacterium ratio 1:100 (dark) and 1:10,000 (light) (n=3 for each condition). **E-H**. Unadsorbed phage recovered at regular intervals from bacteria (strain PAK or CHA) mixed with phages (PAK_P4 or CHA_P1) plotted as the number of free particles relative to the control condition in absence of bacteria (n=3 for each condition, one color per replicate). Adsorption constant values, K, were determined using a linear regression model applied to the natural logarithm of the proportion of unadsorbed phages. In the case of PAK_P4 on strain CHA, only the continuously decreasing values were taken into account to calculate K (the 4 last time points were excluded from the analysis).

To quantify the infection parameters of each phage on each of the two strains, one-step growth (OSG) and adsorption assays were performed with the help of a liquid handling robot to increase the repeatability of independent experiments (see Methods and **Fig. S2**). We found that phage CHA_P1 infection of strain CHA was faster and produced more virions than phage PAK_P4 on strain PAK, with an eclipse period of 19.7 ± 0.9 min and 21.2 ± 1.2 min and a burst size of 80.5 ± 19.1 PFU and 25.9 ± 7.8 PFU, respectively (**Table 1**; **Fig. S3A,B**). PAK_P4 displayed an adsorption constant on non-cognate strain CHA (7.1 ± 1.6 10^-9^ mL/min), which was comparable to its adsorption on cognate strain PAK (8.6 ± 0.6 10^-9^ mL/min) (**Fig. 2E,F**). This finding, together with the inability of phage PAK_P4 to infect strain CHA in liquid medium, suggests the involvement of another mechanism of resistance beyond the initial adsorption step. Surprisingly, the adsorption of phage CHA_P1 on cognate strain CHA was remarkably fast, with a reduction of more than 90% of free phage particles in less than 30 sec. This prevented us from reliably determining the adsorption rate constant, as the absence of intermediate data points precluded robust fitting of a linear regression. (**Fig. 2G**). However, if we considered a biphasic model, we were able to calculate a second phase adsorption rate constant of 3.6 ± 0.7 10^-9^ mL/min. By contrast, we could determine an adsorption rate constant for phage CHA_P1 on strain PAK (1.7 ± 0.7 10^-9^ mL/min), which was however lower than the adsorption constant of phage PAK_P4 on strain CHA (7.1 ± 1.6 10^-9^ mL/min) (**Fig. 2H**).

**Table 1.** EOP, adsorption and one step growth characteristics of the four phages used in this study.

| **Phage** | **Bacteria** | **EOP** | **Adsorption constant (K) ± SD (mL/min)** | **Burst size ± SD (PFU)** | **Eclipse period ± SD (min)** |
|---|---|---|---|---|---|
| PAK_P4 | PAK | 1 | 8.6 ± 0.6 E-09 | 25.9 ± 7.8 | 21.2 ± 1.2 |
|  | CHA | 0.01 | 7.1 ± 1.6 E-09 | No infection |  |
| PAK_P4rec | PAK | 1 | 1.8 ± 0.1 E-09 | 12.3 ± 1.3 | 26.6 ± 1.4 |
|  | CHA | 0.01 | 3.5 ± 0.9E-09 | No infection |  |
| CHA_P1 | PAK | 0.3 | 1.7 ± 0.7 E-09 | 1 log increase of titer |  |
|  | CHA | 1 | not calculable | 80.5 ± 19.1 | 19.7 ± 0.9 |
| CHA_P1rec | PAK | 0.4 | not calculable | 6.4 ± 1.5 | 33.6 ± 1.7 |
|  | CHA | 1 | not calculable | 42.6 ± 14.0 | 20.9 ± 0.4 |

As anticipated from growth kinetics, OSG performed on non-cognate hosts did not yield exploitable information. Nevertheless, we observed a nearly 1-log increase in the amount of phage CHA_P1 released in 50 min (on strain PAK), while phage PAK_P4 levels remained unaffected (on strain CHA) (**Fig. S3C,D**). Overall, comparison of the infectivity of phages CHA_P1 and PAK_P4 confirmed that they display efficient infection parameters on their cognate host, which are strongly negatively affected on non-cognate hosts.

Finally, since phage PAK_P4 infects strain CHA on solid (EOP of 0.01) but not in liquid medium despite its adsorption, we hypothesized that in the latter, strain CHA activates a defense mechanism post-adsorption. Using DefenseFinder (Tesson *et al*, 2024; Néron *et al*, 2023; Tesson *et al*, 2022), we identified several putative phage defense systems in strain CHA, including type I and II restriction-modification systems, and Shedu system, which recognizes free DNA ends of invading phage genomes and cleaves them, thereby blocking phage replication (Ibrahim & Aranjani, 2026; Loeff *et al*, 2025). Conversely, in OSG experiments with chloroform, we did not detect any new virions produced, suggesting that the viral cycle was blocked before the virion assembly step (**Fig. S3C**). This observation points to a putative phage defense mechanism, which would require further experimental validation falling out of the scope of this study.

## *In silico* predictions identify the host recognition domains in the predicted tail fibers of phages PAK_P4 and CHA_P1

Differences in performance of phages CHA_P1 and PAK_P4 on cognate vs. non-cognate hosts, coupled to the sequence homology of structural proteins, motivated us to investigate the feasibility of swapping receptor-binding protein (RBP) domains between these two phages.

We began by identifying phage-encoded genes that were associated with tail fibers, finding three homologous and hypothetical genes within both phages labelled as putative “tail fiber protein” (Gp19, 26 and 28 for PAK_P4, and Gp18, 25 and 27 for CHA_P1) (**Fig. 1**). The amino acid sequence identity for each of these three tail fiber proteins between phages PAK_P4 and CHA_P1 are respectively 35%, 63% and 54% (**Table S2**). To determine which of the three proteins would likely interact with the bacterial receptor, we first obtained an AlphaFold2 prediction of the three dimensional structure of these proteins (Jumper *et al*, 2021). Each pair of homologous proteins (from phages PAK_P4 and CHA_P1) displayed a similar structure (**Fig. 3** and **Fig. S4**). However, only PAK_P4_Gp26/CHA_P1_Gp25 and PAK_P4_Gp28/CHA_P1_Gp27 displayed structural folds similar to those previously reported for contracting tail phages (Hyman & van Raaij, 2018). PAK_P4_Gp26 and CHA_P1_Gp25 formed a long trimeric rod that was predicted straight (**Fig. 3A,B**) or with two or three different curvature levels (**Fig. S5**), while PAK_P4_Gp28 and CHA_P1_Gp27 formed only a straight trimeric fold (**Fig. 3C,D**).

**Figure 3.**
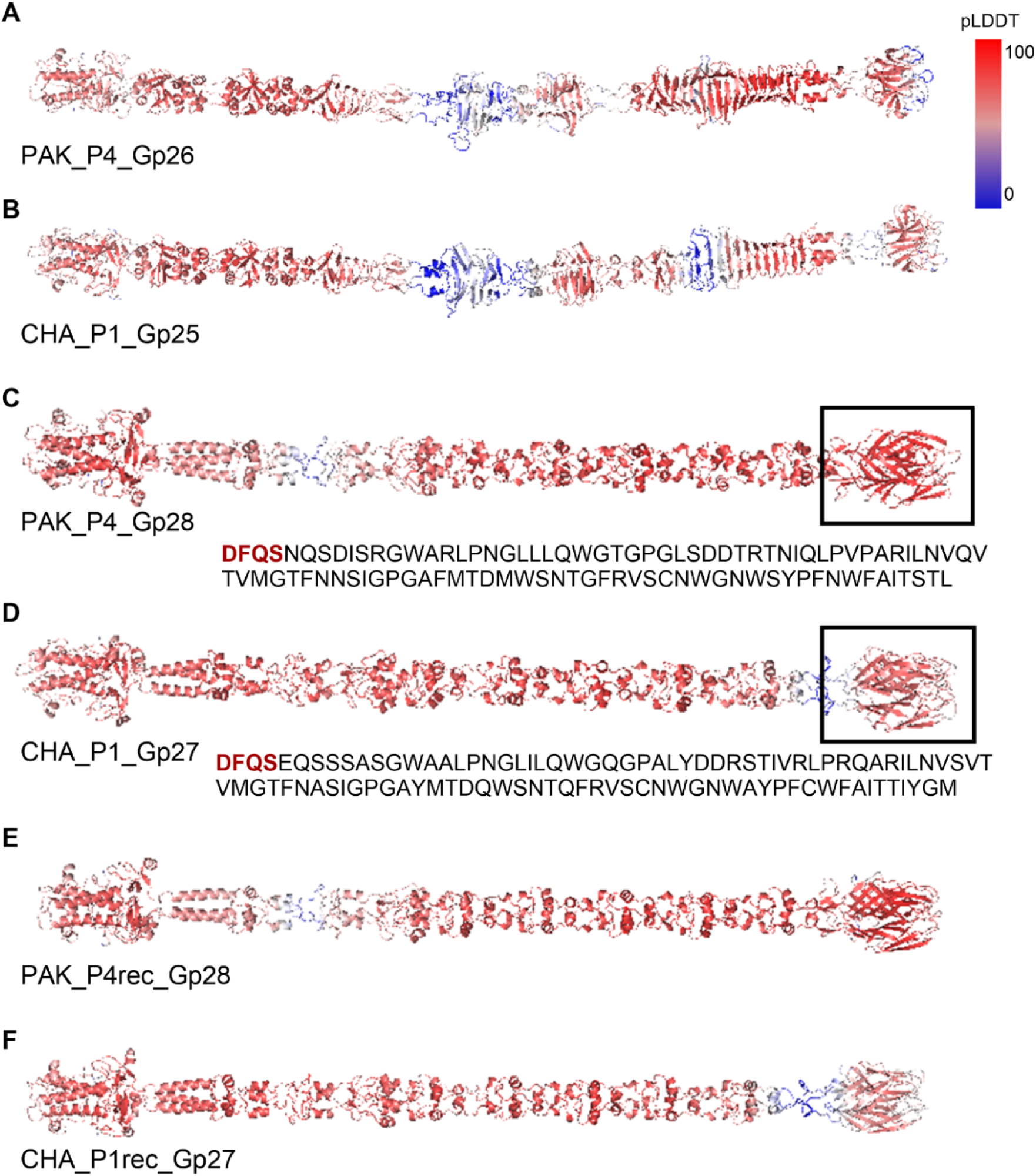
***In silico* characterization of the putative tail fiber proteins from phages PAK_P4 and CHA_P1**.**A,B**. AlphaFold2 predicted structure of the trimers of PAK_P4_Gp26 and CHA_P1_Gp25. **C,D**. AlphaFold2 predicted structure of the trimers of PAK_P4_Gp28 and CHA_P1_Gp27. Black rectangles indicate the location of domains that were swapped. The amino acid sequences of swapped regions are indicated below with the stretch of the four identical amino acids in red (DFQS). **E,F**. AlphaFold2 predicted structure of the trimer of PAK_P4rec_Gp28 and CHA_P1rec_Gp27. The per-residue confidence score (pLDDT) is shown as a color gradient, ranging from low (0–50, blue) to high (90–100, dark red), indicating the predicted local accuracy of the AlphaFold2 model.

We used the Dali server (Holm, 2022) to search for structural homologs of the N-terminal and C-terminal regions of these three pairs of proteins. The best structural matches suggest that PAK_P4_Gp19 and CHA_P1_Gp18 adopt folds typically found in proteins located near the phage tail tip and interacting with the C-terminal region of PAK_P4_Gp26 and CHA_P1_Gp25 respectively. The N-terminal regions of these proteins are positioned to contact the N-terminal regions of proteins PAK_P4_Gp28 and CHA_P1_Gp27. By analogy with structurally characterized systems, we therefore hypothesize that the C-terminal regions of PAK_P4_Gp28 and CHA_P1_Gp27 are exposed and available to interact with the host receptor. We next examined the sequence of the last 100 amino acids of these two proteins, predicted to contain the tail fiber receptor-binding tip, and identified an identical four-amino-acid motif (DFQS) that we exploited to design the swapping of the tips of these tail fibers. We then performed *in silico* the exchange of the corresponding C-terminal regions, which share 74% overall sequence identity (**Fig. 3CD**). By replacing nucleotides 1210 to 1500 from PAK_P4_Gp28 with nucleotides 1198 to 1494 from CHA_P1_Gp27 and reciprocally, we obtained two recombinant proteins that AlphaFold2 predicted to adopt very similar 3D structures compared to the parental proteins (**Fig. 3E,F**). Following these *in silico* simulations, we performed these two swaps by homologous recombination and isolated two recombinant phages, PAK_P4*gp28*Δ(1210-1500)::CHA_P1*gp27*(1198-1494) and CHA_P1*gp27*Δ(1198-1494)::PAK_P4*gp28*(1210-1500), hereafter named PAK_P4rec and CHA_P1rec. These were plaque-purified three times on their cognate hosts before whole-genome sequencing that confirmed the successful exchange of the tip-encoding regions (see Methods). While this study was nearly complete, the cryo-EM structure of phage P7-1, which is closely related to phage PAK_P4 (96.7% identity between P7-1_Gp90 and PAK_P4_Gp26 and 99.6% identity between P7-1_Gp92 and PAK_P4_Gp28) ), revealed that PAK_P4_Gp28/CHA_P1_Gp27 were likely fulfilling the function of STF and PAK_P4_Gp26/CHA_P1_Gp25 the function of LTF (**Table S3**) (Li *et al*, 2026).

## *In vitro* assays of the recombinant phages demonstrate enhanced efficacy of CHA_P1rec against non-cognate host strain PAK

The EOP, growth and eventual lysis over time, OSG and adsorption assays were performed for the two recombinant phages as reported above for the parental phages. In broth, both recombinant phages kept their ability to infect and lyse their cognate host (**Fig. 4A,B**). When comparing their ability to infect and lyse non-cognate hosts, phage PAK_P4rec remained unable to infect and lyse host strain CHA in liquid while still forming some plaques in solid medium (EOP = 0.01) (**Fig. 4C**).

**Figure 4.**
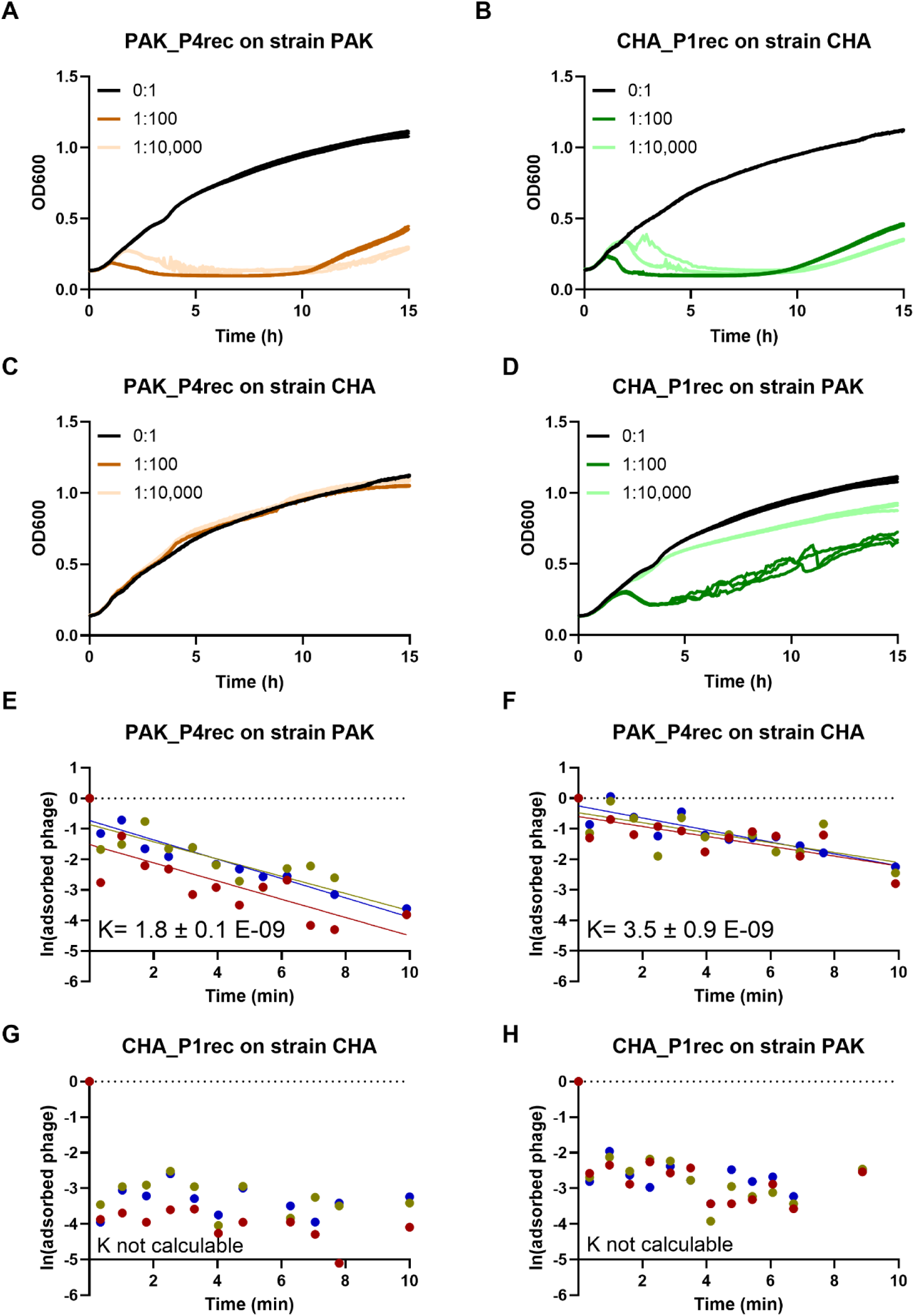
Lysis kinetics and adsorption assays of phages PAK_P4rec and CHA_P1rec **A-D.** Bacteria (strain PAK or CHA) growth was recorded over time in absence (black) or in presence of phages (orange, phage PAK_P4rec; green, phage CHA_P1rec) at indicated phage:bacterium ratio 1:100 (dark) and 1:10,000 (light) (n=3 for each condition). **E-H.** Unadsorbed phage recovered at regular intervals from bacteria (strain PAK or CHA) mixed with phages (PAK_P4rec or CHA_P1rec) plotted as the number of free particles relative to the control condition in the absence of bacteria (n=3 for each condition, one color per replicate). Adsorption constant values, K, were determined using a linear regression model applied to the natural logarithm of the proportion of unadsorbed phages.

Conversely, phage CHA_P1rec showed a marginally higher EOP on strain PAK (0.4) than on strain CHA_P1 (0.3), although this difference was not statistically significant (**Fig. 4D**). In liquid medium, the infection of strain PAK by phage CHA_P1rec was improved with a drop of OD observed at 120 minutes at a phage:bacterium ratio of 1:100. This was reflected on the Phage Score for CHA_P1rec that was nearly twice higher than phage CHA_P1 (0.47 v. 0.27) on strain PAK (**Table S1**). In addition, both recombinant phages were unable to infect a *galU* mutant of strain PAK, as the parental phages (**Fig. S1**), showing that their efficient interaction with bacteria still rely on LPS.

OSG data revealed that the two recombinant phages exhibited reduced fitness on their respective cognate hosts with a lower burst size and extended eclipse periods (12.3 vs 25.9 PFU and 26.6 vs 21.2 min; **Table 1**). Towards non-cognate hosts, PAK_P4rec was not able to infect strain CHA and the amount of phage CHA_P1rec infecting strain PAK increased by 1-log following an eclipse time of 33.6 ± 1.7min (**Table 1** and **Fig. S6**).

We also found that phage PAK_P4rec adsorption was unaffected on both strain PAK (1.8 ± 0.1 10^-9^ mL/min versus 8.6 ± 0.9 10^-9^) and CHA (3.5 ± 0.9 10^-9^ mL/min versus 7.1 ± 1.6 10^-9^) (**Fig. 4E,F**). Surprisingly, phage CHA_P1rec not only kept its very fast adsorption on strain CHA but extended it to strain PAK (**Fig. 4G,H**).

Therefore, swapping the C-terminal domain of the STF between phages PAK_P4 and CHA_P1 did not alter the adsorption step on their cognate hosts. However, on non-cognate hosts, while PAK_P4rec similarly adsorb to strain CHA as PAK_P4, the swap conferred a major adsorption gain to CHA_P1rec on strain PAK. Notably, rapid adsorption was not strictly associated with the swapped tip, as PAK_P4rec did not acquire this capacity. We subsequently investigated whether these exchanges impacted the therapeutic efficacy of these phages in an *in vivo* context.

## The therapeutic efficacy of CHA_P1 is not altered by the STF tip swap

The therapeutic efficacy of phages was assessed using a murine acute pneumonia model induced by either bioluminescent *P. aeruginosa* strains, PAK or CHA, which allow the dynamic monitoring of bacterial growth in live animals over time. In addition to the quantification of emitted light over time, bacteria and phage contents were assessed in lungs collected at a fixed end point (28 h post-infection; p.i.). First, we infected mice with a lethal dose of strain CHA (3 × 10^6^ CFU) to evaluate the efficacy of parental phage CHA_P1 and PAK_P4 (1.5 × 10^6^ PFU). Despite using a relatively high phage:bacterium ratio of 1:2, all animals treated by phage PAK_P4 exhibited acute disease and reached predefined humane endpoints at 22 h p.i. without any sign of a reduced infection by contrast to treatment with phage CHA_P1 (**Fig. S7**). The lack of *in vivo* efficacy of phage PAK_P4 coupled to the lack of improved infection parameters of phage PAK_P4rec on strain CHA (lack of new virions produced during OSG, absence of lysis in liquid medium and a low EOP of 0.01 in solid medium), led us to not test the *in vivo* therapeutic potential of the latter (unjustified animal use). In contrast, we could evaluate the efficacy of the recombinant phage CHA_P1 on PAK-infected mice as both phage CHA_P1 and PAK_P4 were previously shown to be efficient. Here, we set a low dose of phages (phage:bacterium ratio of 1:100) to potentially detect small variations in the kinetics of the infection that we monitored dynamically by live imaging. Animals infected with strain PAK (5 × 10⁶ CFU) at t=0 h received 2 h later a single dose of either phage PAK_P4, CHA_P1 or CHA_P1rec (5 × 10^4^ PFU) along with an untreated control group that received PBS. Compared to the untreated control group, in which infection proceeded with a nearly continuous increase of the amount of emitted light over time, the three phage-treated groups rapidly control bacterial growth, as demonstrated by the decrease or stable amount of emitted light (**Fig. 5A**). We noticed that phage PAK_P4 led to a more rapid reduction in light intensity decreasing to the limit of detection at 23 h p.i., while CHA_P1 and CHA_P1rec-treated groups displayed comparable patterns with a rapid control of bacterial growth followed by a flattened profile of emitted light over time. At 23 h p.i. the average radiance from PAK_P4-treated group was significantly lower (p=0.0006 and p<0.0001; Mann-Whitney test) compared to CHA_P1-treated and CHA_P1rec-treated groups, which were undistinguishable, testifying the higher efficacy of PAK_P4 *in vivo* (**Fig. 5B**). At the endpoint, mice lungs were harvested and bacterial loads confirmed the observations from the emitted light data (**Fig. 5C**) with CFU loads from PAK_P4-treated mice 3-log lower than from the two other phage-treated groups. The PFU loads from the three phage-treated groups were similar showing that each phage had amplified 200-fold to reach 8 × 10^6^ PFU/mL in the lungs (**Fig. 5D**). The therapeutic efficacy of phages CHA_P1 and CHA_P1rec was undistinguishable despite harboring a distinct tip on their STF. CHA_P1rec also remained less efficient than phage PAK_P4 during the early time points, which shows that despite its strong increase in adsorption rate on strain PAK this phage does not match PAK_P4 efficacy on its cognate host.

**Figure 5.**
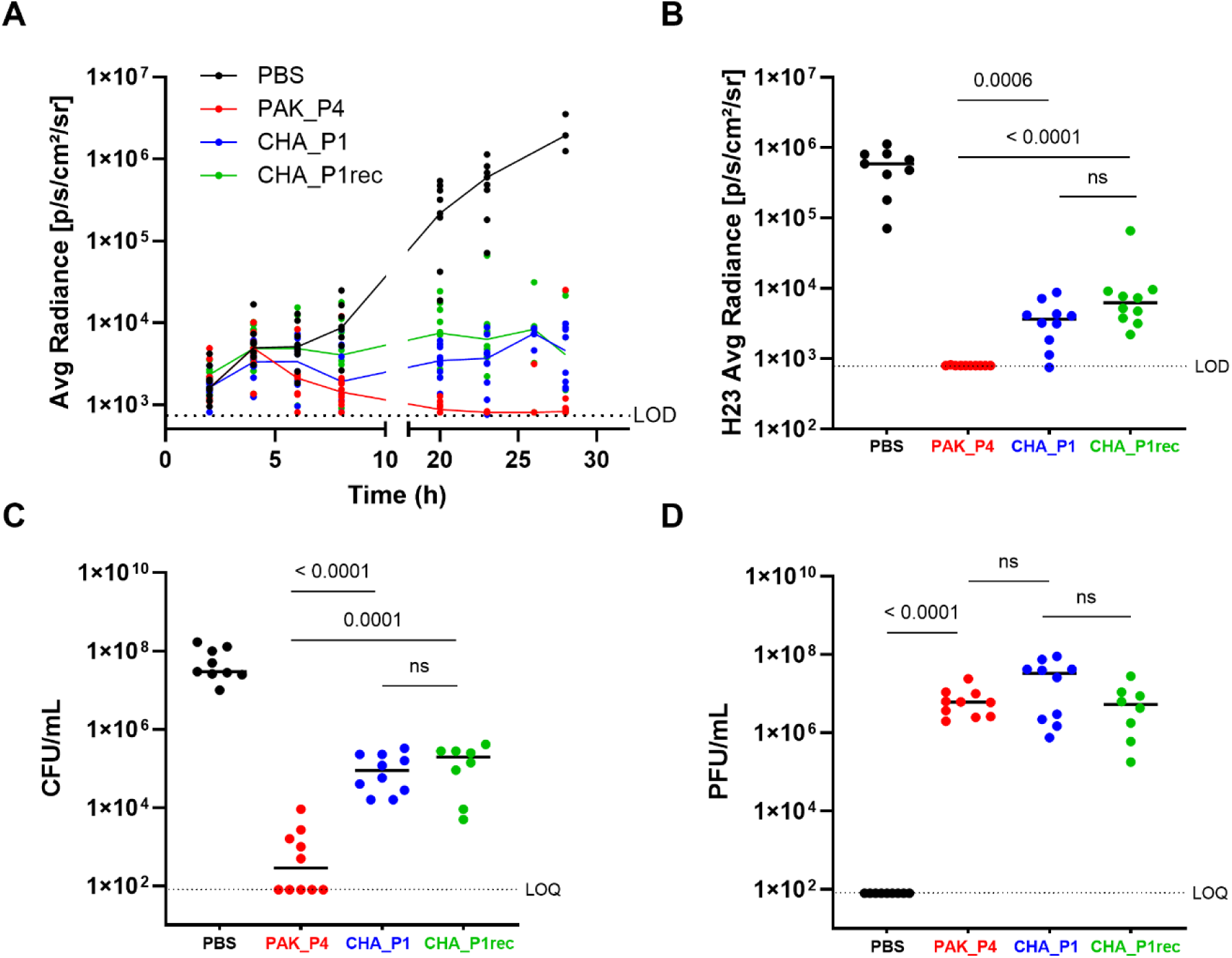
Comparative efficacy of phages for treating murine pneumonia Mice were infected by strain PAK (5 10^6^ CFU) and treated with either PBS as a control (n=10), phage PAK_P4 (n=10, 5 10^4^ PFU), phage CHA_P1 (n=10, 5 10^4^ PFU) or phage CHA_P1rec (n=10, 5 10^4^ PFU) with n=2 independent experiments for each group. **A.** Average radiance (p/s/cm²/sr) over time of the emitted light from the lung area of mice. The line connects the median values at each time points. **B.** Average radiance values at 23h post infection for each of the above-described animals with the median value per group indicated by an horizontal bar. **C**. Bacterial loads (CFU/mL) in lungs homogenates obtained from animals still alive at 28 h post-infection for each animal with the median value per group indicated by a horizontal bar. **D.** Phage loads (PFU/mL) in the same lungs homogenates reported in panel C. Indicated p values (Mann-Whitney test); ns, not significant; LOD, limit of detection; LOQ, limit of quantification).

## Discussion

While recognition between RBPs and host receptors defines phage host range, adsorption efficiency is a major determinant of infection kinetics. We investigated the adsorption of two *P. aeruginosa* phages, PAK_P4 and CHA_P1, and their recombined versions, PAK_P4rec and CHA_P1rec, in which the distal tip of their homologous STF was swapped. Combining *in vitro* and *in vivo* assays, we found that the rapid adsorption of phage CHA_P1 on its cognate host strain CHA was preserved in phage CHA_P1rec and extended to strain PAK, correlating with an enhanced lysis in broth of the non-cognate host (Phage score 0.47 vs. 0.27). However, this improved *in vitro* performance did not confer therapeutic advantage *in vivo*. Within the limits of our experimental system, these results indicate that increasing phage adsorption alone is insufficient to improve treatment outcome.

The recent structural characterization of the closely related *Pakpunavirus* phage P7-1 (Li *et al*, 2026) supports the identification of PAK_P4_Gp28 and CHA_P1_Gp27 as short-tail fibers, suggesting that the exchanged domains participate in the later stages of phage adsorption. However, the asymmetric effects of STF tip swapping indicate that additional structural determinants influence phage–host interactions. Furthermore, the inability of PAK_P4rec to productively infect strain CHA in liquid medium despite measurable adsorption suggests that post-adsorption events may limit infection independently of receptor recognition.

Both phages CHA_P1 and CHA_P1rec successfully infect strain PAK in solid medium (EOP of 0.3 and 0.4 respectively), however, adsorption of phage CHA_P1rec is very rapid on both strain PAK and strain CHA, while adsorption of phage CHA_P1 is as fast only on strain CHA (**Fig. 2G-H and Fig. 4G-H**). Therefore, swapping the C-terminal tip of the STF of phage PAK_P4 into phage CHA_P1 modifies the binding of this phage to its receptor and improves its capacity to infect strain PAK in broth (**Fig. 4D**). We speculate that when the tip of phage PAK_P4 STF recognizes its receptor at the surface of strain PAK it induces a conformational change, facilitating the adsorption of the virion. Alternatively, the overall conformation of the recombinant STF could slightly modify the tail structure and enhance its adsorption. However, since the phage PAK-P4rec that displays the STF tip of phage CHA_P1 did not acquire the capacity to rapidly adsorb on strain CHA, we must conclude that other structural determinants are involved in this phenotype. Recently, Meneses et al. showed that a biofilm-adapted anti-*P. aeruginosa* phage PE1 (Pbunavirus with myovirus morphology; 66.6kb) mutant displayed a similar very fast adsorption on its host. Single point mutations in the phage LTF distal tip and two baseplate proteins were sufficient for the PE1 mutant to adsorb fast on strain PAO1 with additional ability to infect strains with truncated lipopolysaccharide (LPS) molecules (Meneses *et al*, 2025).

In myoviruses, phage adsorption is classically described as a two-step process: an initial reversible attachment mediated by LTFs followed by an irreversible binding (mediated by several structural proteins including STFs) that triggers DNA ejection (Leprince & Mahillon, 2023). Storms and Sauvageau described three mathematical models for adsorption: (i) the first-order model, assuming continuous adsorption at a constant rate, (ii) the sequential model composed of two components – a first rapid adsorption followed by a slower one; and (iii) the adsorption efficiency model. The first two models assume all phages will eventually adsorb, while the third accounts for a heterogeneous phage population, where some phages adsorb irreversibly and others fail to adsorb (defined as efficiency), resulting in a plateau in free phage titer (Storms & Sauvageau, 2015). This heterogeneity can arise from phage population diversity, bacterial receptor variability, or environmental factors (Høyland-Kroghsbo *et al*, 2013; Dąbrowska & Abedon, 2019; Abedon, 2023; Storms *et al*, 2010, 2012). Here, with our set of four phages and two strains we observed these three distinct models. For phage PAK_P4 on strain PAK, phage PAK_P4rec on both strains, and phage CHA_P1 on strain PAK, the continuous adsorption kinetics suggest a first-order model (**Fig. 2E-H and Fig. 4E-F)**. In contrast, phage CHA_P1rec on both strains and PAK_P4 on strain CHA exhibited a first rapid phase then a plateau in free phage titer, consistent with the adsorption efficiency model (**Fig. 2F and Fig. 4G–H**). Finally, phage CHA_P1 on strain CHA displayed a biphasic adsorption pattern, characterized by a rapid initial adsorption phase followed by a slower continuous decline in free phage titer, consistent with the sequential adsorption model (**Fig. 2G**). Altogether these observations highlight the complexity of determinants involved in phage adsorption and underscore the challenge predicting how natural or engineered variations in the tips of tail fibers could affect this process.

We previously showed that the therapeutic efficacy of *P. aeruginosa* phages in a murine pneumonia model could be predicted from their capacity to lyse the target strain in liquid culture (Henry *et al*, 2013): phage LUZ19, which lyses strain PAK in 250 min, allowed the survival of 40% of infected animals, whereas phage PAK_P4, which lyses the same strain in 60 min, led to 75% survival at an identical phage:bacterium ratio. Similar correlations were reported for phage 1513 infecting Klebsiella pneumoniae (Cao *et al*, 2015) and phage Bφ-R2096 infecting *Acinetobacter baumannii* (Jeon *et al*, 2019). Here, however, we found that phages that only minimally affect bacterial growth in liquid medium at a phage:bacterium ratio of 1:100 can nonetheless exhibit strong therapeutic efficacy *in vivo*. This observation echoes our finding that enhanced adsorption of CHA_P1rec did not translate into improved treatment outcome, and together these results challenge the common practice of selecting therapeutic candidates based solely on bacterial density reduction in liquid culture. Our data rather suggest that screening assays should better reflect the conditions phages encounter *in vivo*, accounting for abiotic factors such as the spatial distribution of phages and bacteria (Rodriguez-Gonzalez *et al*, 2024; Sousa & Rocha, 2019) and biotic factors such as the host immune response (Dąbrowska & Abedon, 2019; Zborowsky *et al*, 2025).

Overall, we showed that swapping the distal tip of the STF between *Nankokuvirus* and *Pakpunavirus* phages preserves the ability of these phages to infect their cognate hosts despite an overall sequence identity of only 74%. This strategy modulated *in vitro* adsorption efficiency in an asymmetric manner: replacing the STF tip of CHA_P1 with that of PAK_P4 markedly increased adsorption to, and lysis kinetic efficacy on, strain PAK, whereas the reciprocal swap left the adsorption properties of PAK_P4 unchanged. Together with our *in vivo* findings, these results establish STF tips as tractable modules for tuning phage-host interactions at the adsorption step, while reinforcing the conclusion that optimizing this single parameter is insufficient to predict or improve therapeutic efficacy.

## Methods

### Bacterial strains and phages used in this study

The two *P. aeruginosa* strains, PAKlumi and CHAlumi, are derivatives of strains PAK and CHA carrying on their chromosome the *luxCDABE* operon from *Photorhabdus luminescens*. Strain PAKlumi was previously reported (Debarbieux *et al*, 2010; Moir *et al*, 2007), while CHAlumi was constructed using a mini-Tn7 vector allowing for integration of single-copy genes into bacterial chromosomes at attTn7 sites (Choi & Schweizer, 2006). Briefly, electro competent CHA cells were transformed with both the pUC18-mini-Tn7T-Gm-lux (encoding the *luxCDABE* operon) and the helper plasmid pTNS2 (encoding the Tn7 site-specific transposition pathway). The chromosomal insertion was checked by PCR, while bioluminescence was detected using the IVIS system (Revvity). For simplification, PAKlumi and CHAlumi strains were called PAK and CHA throughout this study. LMD1334 is a PAK strain carrying a non sens mutation (TGC to TGA) in *galU* leading to early termination at amino acid 242.

The hypothetical defense system of strain CHA were found using DefenseFinder (Tesson *et al*, 2024). The *Vandenendeviridae* PAK_P4 (93kb; NC_022986.1) and CHA_P1 (88kb; NC_022974 ) were previously reported (Henry *et al*, 2015). The updated annotation of their genomes was performed using the Pharokka workflow (Bouras *et al*, 2022).

Bacteria were grown on LB Lennox media (solid and liquid) at 37°C with the addition of gentamycin (20 µg/mL) when requested. Phage titration was performed by spotting serial 10-fold dilutions on agar plates previously covered by a lawn of the tested bacteria from an exponential growing liquid culture.

## Efficiency of plaquing and host range

Efficiency of plaquing (EOP) of phages PAK_P4 and CHA_P1, PAK_P4rec and CHA_P1rec was determined in triplicate on the same day on both the PAK and the CHA strains. The EOP was calculated as the ratio of the phage titer on the tested strain to the phage titer on its cognate host. The susceptibility of strain LMD1334 to the above phages was assessed with phage stocks using strain PAK as control.

## Bacterial growth and lysis over time

An overnight culture of bacteria was diluted (1/100) in fresh medium and incubated at 37°C with agitation during approximately 2 h and subsequently diluted to OD_600_=0.2 before to be dispensed (150 µL in triplicate) in a 96-well plate. Using a multichannel pipette, 50 μL of a prepared serial dilution of phage to assess different phage:bacterium ratio, or medium for the control wells, were transferred to the wells and the plate was placed in a plate reader set at 37°C for recording optical density at 600 nm every 5 min during 15 h with continuous shaking.

The phage score was calculated as:

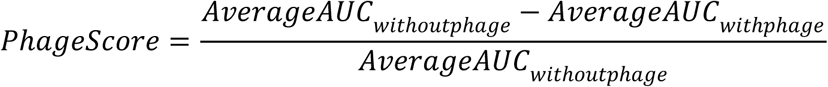

With AUC is the area under the curve of the lysis kinetics (Konopacki *et al*, 2020).

## Adsorption and one-step growth assays

To minimize variations between biological replicates we developed two protocols to perform adsorption and one-step growth assays using a liquid-handling robot (TECAN Evo200). The protocols were set to perform simultaneously three biological replicates and one control condition, generating a total of 12 time-point samples.

Briefly, a volume of 4.9 mL of bacteria at OD_600nm_=0.2 was dispensed in four wells of a 24-deep well plate and placed in a 37°C heat block, static for the adsorption assay and shaking for the OSG assay. Two mL of a phage suspension at the desired concentration were also placed in a dedicated well of the plate. At t=0, the robot introduces 100 µL of the phage suspension in each of the wells containing bacteria to reach a phage:bacterium ratio of 1:100.

For the adsorption assay, 12 µL samples were taken every 30 s and introduced in a 96- deep well plate (maintained at 4°C) containing LB medium and chloroform (100µl of each) and mixed by allowing the sample to be pipetted in and out three times. After the run, all samples were titered on solid medium covered by the host used for the assay. The natural logarithm of the free phage fraction was plotted against time, and the adsorption constant, K, was calculated as the slope of the straight line obtained by linear regression (y=ax+b) divided by the initial concentration of bacteria.

For one-step growth assays, after two 20-fold dilutions, the same procedure was used with samples taken less frequently along 45–65 minutes. 200 µL were taken at each time point and introduced in a chloroform-containing deep well as above. After the run, all samples were titered on solid medium covered by the host used for the assay.

The eclipse period is defined as the time to produce the first intracellular functional virions and was obtained from the chloroform-treated samples (bacterial cell wall disruption). This value was calculated as the time needed to reach a 200% increase in titer from baseline (bottom plateau), based on the equation describing the evolution of phage titers according to time, obtained from a nonlinear regression (log(agonist) vs. response – Variable slope (4 parameters)) (**Fig. S2**).

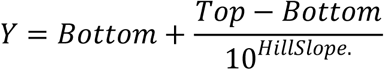

Where *Bottom* and *Top* represent the free phage titers at beginning and end of the experiment, respectively. *HillSlope* describes the steepness of the fitted curve, while EC50 represents the time at which the free phage titer reaches half the difference between *Top* and *Bottom*.

The burst size was calculated as the number of new virions produced from one phage.

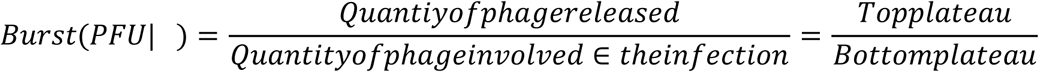

## Phage amplification and purification

For each phage, a 500 mL culture of bacteria (OD_600_ = 0.2) was infected by a phage at a phage:bacterium ratio of 1:1000 and incubated at 37°C with agitation. When the OD_600_ value dropped below 0.1, the lysate was sterilized by filtration through two consecutive in-line filters (pore size, 0.45 and 0.2 µm; Sartopore 300, Sartorius) then stored at 4°C before use for *in vitro* assays. For *in vivo* experiments, further purification steps were required to remove culture medium, endotoxins and bacterial debris. The lysates were concentrated and washed in PBS by tangential flow filtration using an ultrafiltration cassette (Vivaflow 200, 100 kDa, Sartorius). Endotoxins were then removed with two passages on Thermo Scientific^TM.^Pierce ^TM^ High Capacity Endotoxin Removal Resin. Residual endotoxin levels were quantified (EndoZyme II, Biomerieux) according to European Pharmacopoeia guidelines and manufacturer instructions and were in the range of 1 to 10 EU/mL for suspensions of 10^11^ PFU/mL. Purified phage suspensions were then stored at 4°C.

## Cloning of the tips of tail fiber genes

Primers used to amplify the coding region of the tips of PAK_P4_gp28 and CHA_P1_gp27 are listed in **Table S4**. PCR products were cloned by *in vitro* Gibson assembly (NEB, E2611S) in plasmid pJN105 (carrying a gentamycin resistance marker) together with 500 bp flanking regions upstream and downstream of the PCR-amplified regions to give pJN105-PAK_P4_Gp28:c1210_1500 and pJN105-CHA_P1_Gp27:c.1198_1494. These plasmids were first introduced into chemically competent *E. coli* DH5α cells for propagation, then extracted and sequenced, and subsequently electroporated into the strain PAK.

## Obtention and isolation of recombinant phages

Overnight liquid cultures in LB with gentamycin (20 µg/mL) of strain PAK containing pJN105-PAK_P4_Gp28:c1210_1500 or pJN105-CHA_P1_Gp27:c.1198_1494 plasmids were diluted into LB, incubated to obtain OD_600_=0.2 and infected with phage CHA_P1 (phage:bacterium ratio 10:1) or phage PAK_P4 (phage:bacterium ratio 10:1), respectively. After 7 min, the time at which the majority of phages have adsorbed to bacteria, cultures were centrifuged for 3 min at 5,000 x g, supernatants removed and cells resuspended in 10 mL of fresh medium supplemented with gentamycin. This washing step was repeated 3 times. Then, cells were incubated for 4 to 5 h at 37°C with shaking, before centrifugation (3 min at 5,000 x g) and supernatants were filtered at 0.2 µm. Enrichment and isolation of recombinant phages (PAK_P4rec on strain PAK and CHA_P1rec on strain CHA) were performed by the Dilution-Amplification-Screening method as indicated in (Ramirez-Chamorro *et al*, 2021). During the last step, a total of 40 individual plaques were picked and checked for the presence of the modified STF sequence by PCR. Among positive plaques, two were randomly selected and plaque purified three times before being amplified for DNA extraction and sequencing. One plaque of each recombinant phage gave rise to PAK_P4rec (PAK_P4*gp28*Δ(1210-1500)::CHA_P1*gp27*(1198-1494) (PZ692401) and CHA_P1rec (CHA_P1*gp27*Δ(1198-1494)::PAK_P4*gp28*(1210-1500) (PZ692402) isolates. In addition to the intended recombination, the genome of CHA_P1rec carried a single point mutation located in *gp11* (C to A at position 8237), which changes Ser to Arg in the predicted tail sheath protein, while no additional mutation was detected in the PAK_P4rec genome. Subsequent amplifications and purifications were performed as indicated above.

## Ethics statement

Eight weeks-old BALB/cJRj male mice (Janvier Labs) were housed in the animal facility in accordance with French and European regulations on the care and protection of laboratory animals. Protocols were approved by the veterinary staff of the Institut Pasteur animal facility and the National Ethics Committee (APAFIS #26874-2020081309052574 v8). A total of 58 mice were used for this study.

## Murine pneumonia model

Mice were anesthetized by intraperitoneal injection of a mixture of ketamine (10 mg/mL) and xylazine (1 mg/mL) in a solution of NaCl 0.9%. An exponentially growing culture of either PAK or CHA strains was washed three times in PBS before absorbance (600 nm) was adjusted to obtain the desired concentration in PBS. Mice were infected with a single intranasal administration of 40 µL (5 10^6^ CFU for strain PAK and 3 10^6^ CFU for strain CHA). At 2 h post infection, 40 µL of a suspension of phage (5 10^4^ PFU for PAK-infected animals and 1.5 10^6^ PFU for CHA-infected animals) were administered intranasally. The progression of the infection in live animals was monitored by measuring the luminescence (IVIS, Perkin Elmer) produced by the bacteria from the lungs area of mice that were anesthetized by isoflurane inhalation during the bioluminescence signal recording. LivingImage software was used to quantify emitted photons within a consistent region of interest (ROI of 2.5 x 3 cm), corresponding to the chest area. At endpoints, lungs were collected and kept on ice in C tubes (gentleMACs^TM^, Miltenyi Biotec) containing 1 mL PBS, before homogenization with a tissue dissociator (gentleMACS Octo Dissociator, Miltenyi Biotec). Samples were serially diluted and plated on cetrimide agar to count CFU or on LB Lennox agar previously covered by the tested strain to count PFU.

## Phage DNA Extraction and sequencing

Phage DNA was extracted using a classical phenol-chloroform method. First, libraries were prepared using the Collibri PS DNA Library Prep Kit for Illumina Systems (Thermo Fisher Scientific). Paired-end sequencing with a read length of 50 bp and 100× coverage was performed on the NextSeq 2000 (BIOMICS, Institut Pasteur, Paris). Read quality was assessed using FastQC. De novo assembly was performed using SPAdes and Blast was used to validate the best contig. Mutations were identified by mapping reads from each phage against its reference genome using Breseq Variant Report (v0.33), and each detected single nucleotide polymorphism (SNP) was manually reviewed. The presence of each identified mutation was confirmed by Sanger sequencing. DNAapler, Pharokka and mafft were used for genome reorientation, genome annotation and multiple sequence alignments, respectively.

## Data availability

All raw data are available in the Dataset S1.

## Acknowledgments

We thank Tao XU (Phagein, China) for his help in constructing the strain CHAlumi; Guy Schoehn and the IBS IT team for the support and access to the IBS GPU/AI server; the members of the animal facility of Institut Pasteur, the recombinant protein production platform for access to the EVO200 Tecan instrument. We also thank AP-HP (Assistance Publique-Hôpitaux de Paris) for supporting LTe through the “Année Médaille” funding program (Master research project). This work was partially supported by a grant from the National Institutes of Health (1R01AI146592 to LD). We acknowledge the PESSOA 2025 Program N° 52873PJ - Cooperation Agreement for supporting LD, LTa and CS. We thank Prof. JS Weitz (University of Maryland) and Prof. JJ Barr (Monash University) for critically reading the manuscript. A CC-BY public copyright license has been applied by the authors to the present document and will be applied to all subsequent versions up to the Author Accepted Manuscript arising from this submission, in accordance with the grant’s open access conditions.

---

**Supplementary Figure 1.**
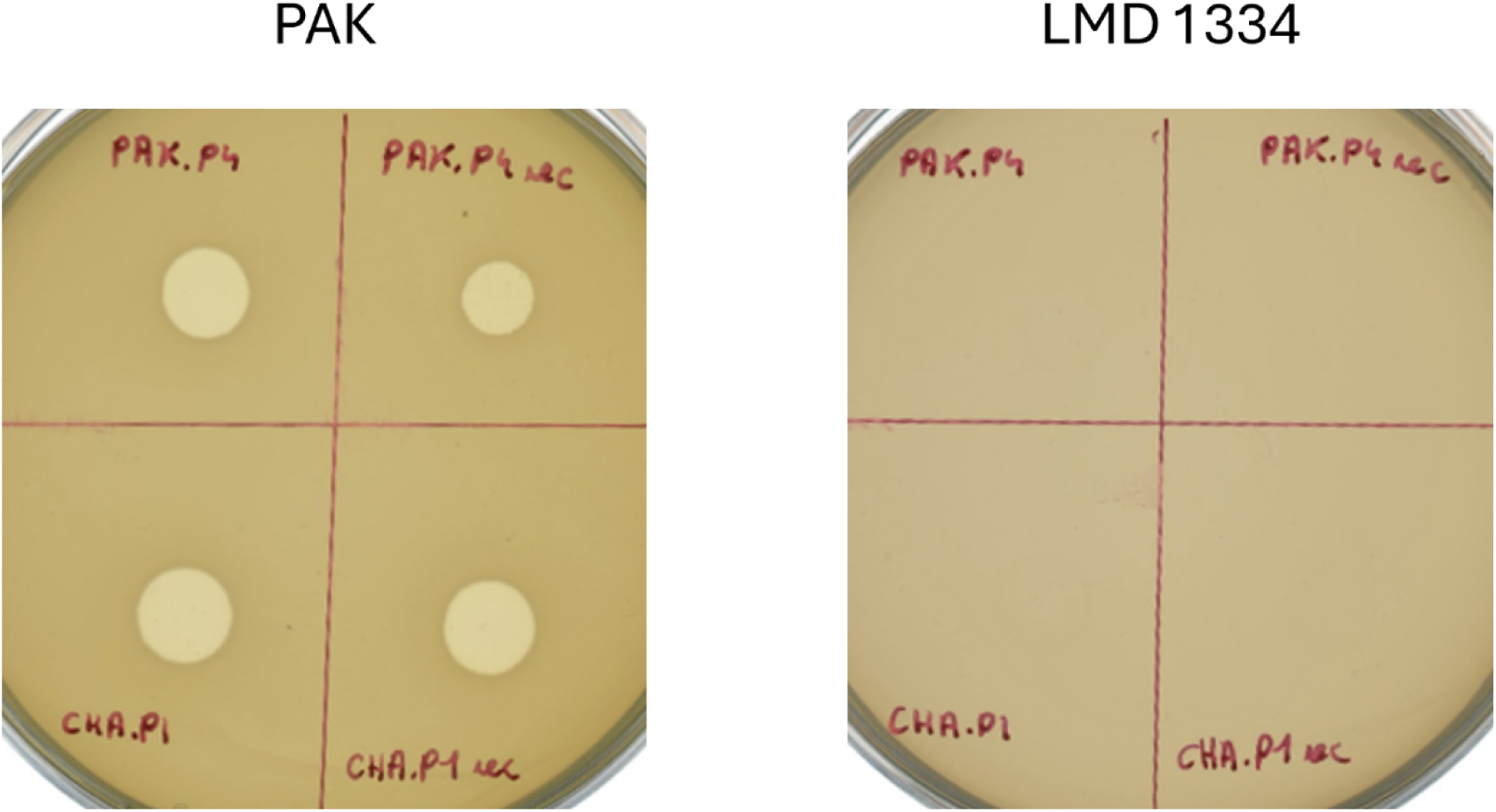
Spot test on strain PAK and LMD1334 (*galU* mutant derivative of strain PAK) of parental (left columns) and recombinant (right columns) phages PAK_P4 and CHA_P1. A drop of 4 µL of each phage suspension at 10^8^ PFU/mL was spotted on LB agar plates previously covered by the tested strain.

**Supplementary Figure 2.**
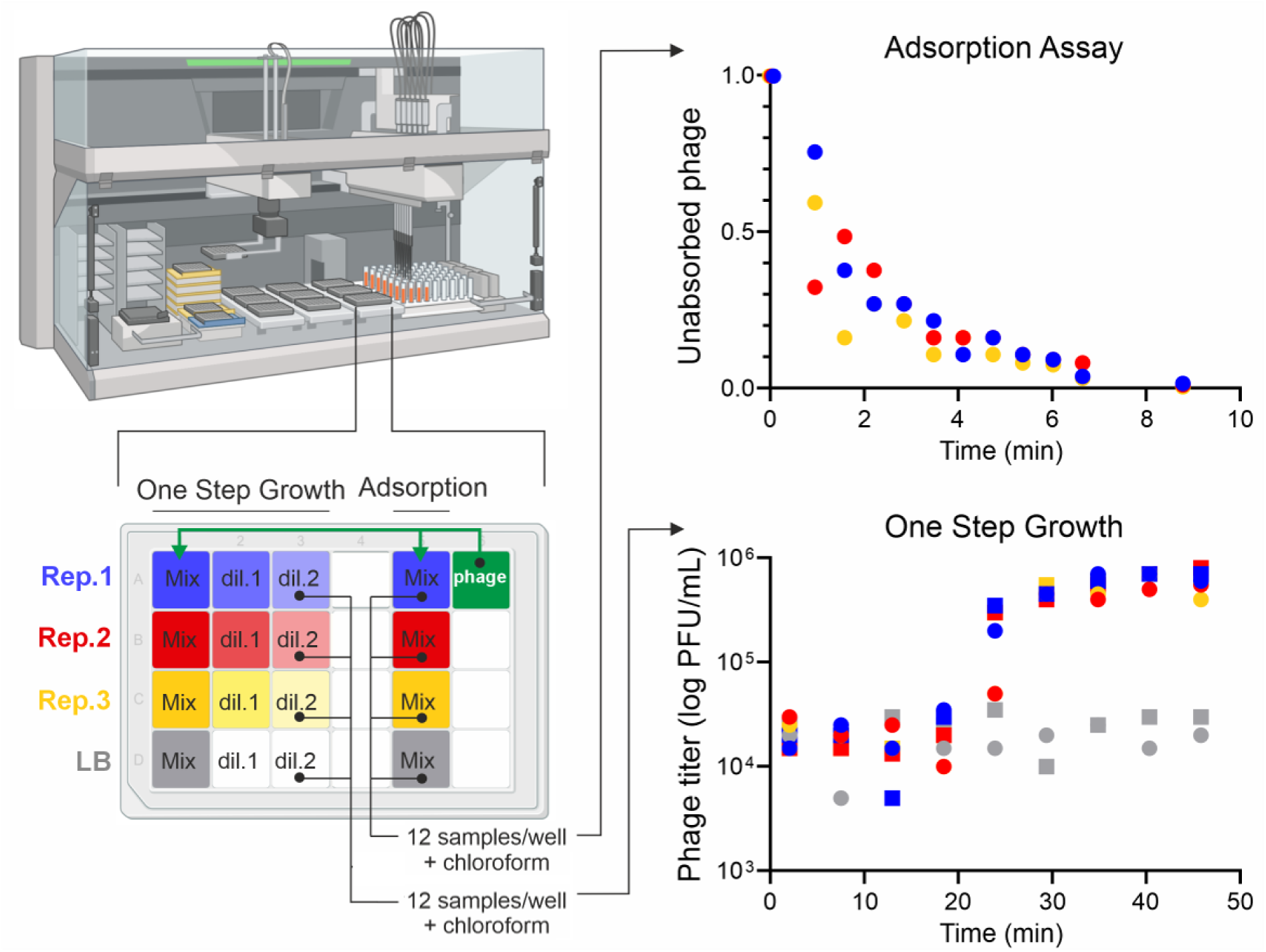
Schematic representation of the semi-automatic method to perform one step growth and adsorption assays. This illustration represents how the different samples are organized within a 24-deep-well plate introduced into a liquid-handling robot (TECAN Evo 200) to perform OSG and adsorption assays. Plots from unpublished experiments represent triplicate data (blue, red, yellow) obtained in parallel from three independent bacterial cultures. Data points shown in gray correspond to the condition without bacteria. See Method section for a description of the steps performed by the liquid-handling robot

**Supplementary Figure 3.**
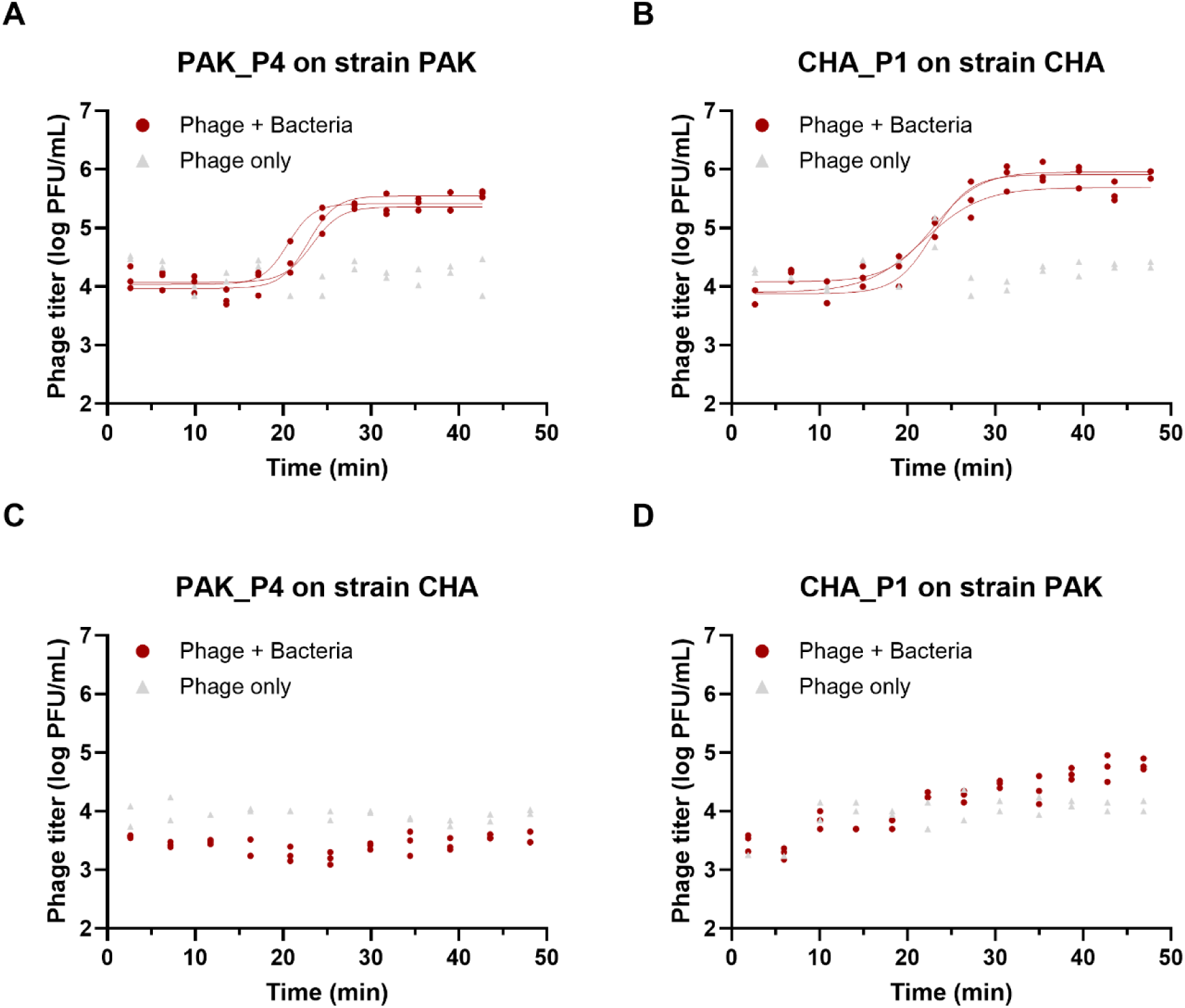
One step growth assays for phages PAK_P4 and CHA_P1. **A-D.** Phage titers (PAK_P4, **A,C**; CHA_P1, **B,D**) quantified over time in medium where bacteria (strain PAK, **A,D**; strain CHA, **B,D**) have been infected at T0 with a phage:bacterium ratio of 1:100. At each time point one sample was mixed with cold medium (black circles, n=3) or cold medium with 25% chloroform (red squares, n=3). Phage titer in the absence of bacteria was used as a control for each assay (gray triangle, n=3). Nonlinear regression was fitted from each biological replicate using a log(agonist) vs. response curve with variable slope (four-parameter logistic regression). Burst size and eclipse periods were calculated from this regression. For phage PAK_P4 on strain CHA (**C**) and phage CHA_P1 on strain PAK (**D**), the nonlinear regression failed to converge.

**Supplementary Figure 4.**
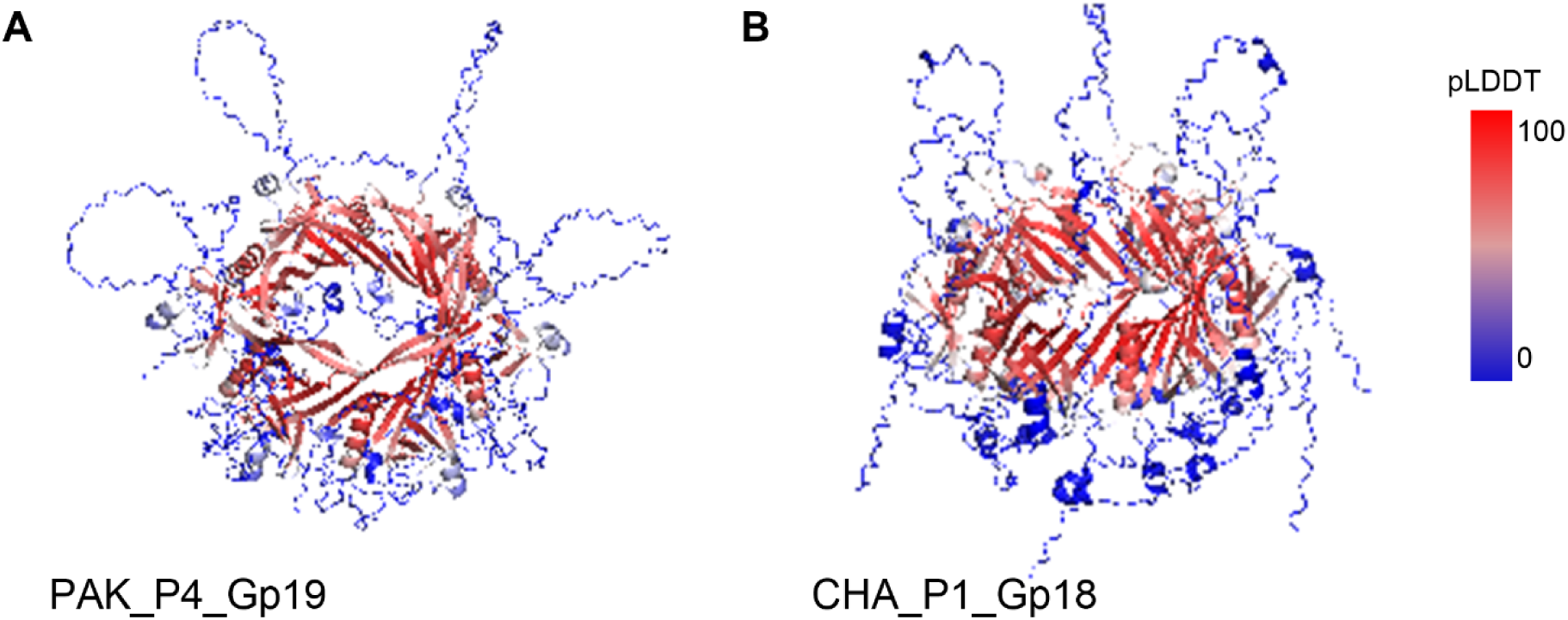
***In silico* characterization of the shortest putative tail fiber proteins from phages PAK_P4 and CHA_P1**.AlphaFold2 predicted structure of the hexamers of PAK_P4_Gp19 (**A**) and CHA_P1_Gp18 (**B**). The per-residue confidence score (pLDDT) is shown as a color gradient, ranging from low (0–50, blue) to high (90–100, dark red), indicating the predicted local accuracy of the AlphaFold2 model.

**Supplementary Figure 5.**
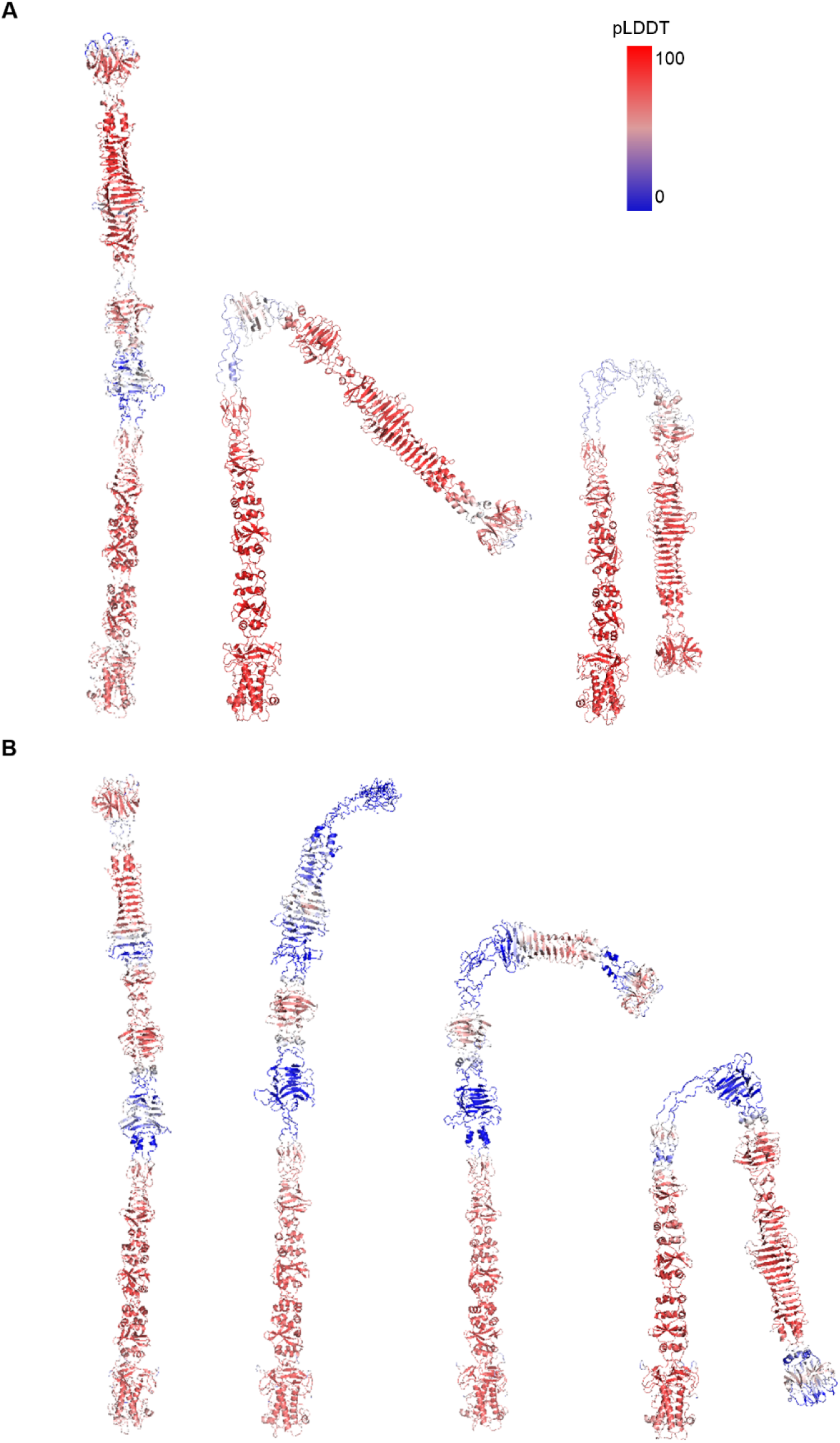
*In silico* characterization of the different folding of PAK_P4_Gp26 and CHA_P1_Gp25. AlphaFold2 predicted structure of the trimer of (**A**) PAK_P4_Gp26 and (**B**) CHA_P1rec_Gp25 and the different curvatures. The per-residue confidence score (pLDDT) is shown as a color gradient, ranging from low (0–50, blue) to high (90–100, red), indicating the predicted local accuracy of the AlphaFold2 model.

**Supplementary Figure 6.**
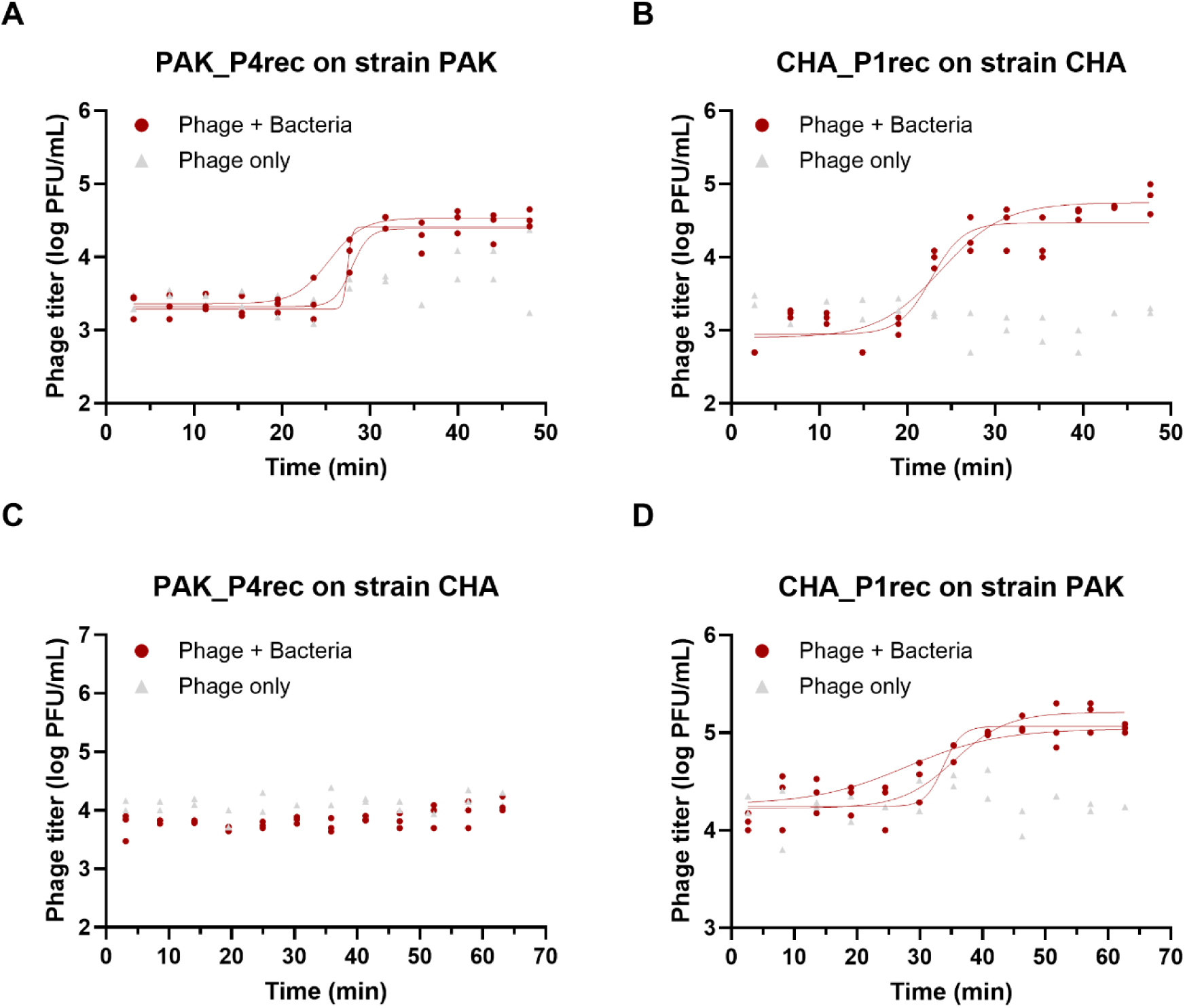
One step growth assays for phages PAK_P4rec and CHA_P1rec. **A-D.** Phage titers (PAK_P4rec, **A,C**; CHA_P1rec, **B,D**) quantified over time in medium where bacteria (strain PAK, **A,D**; strain CHA, **B,D**) have been infected at T0 with a phage:bacterium ratio of 1:100. At each time point one sample was mixed with cold medium (black circles, n=3) or cold medium with 25% chloroform (red squares, n=3). Phage titer in the absence of bacteria was used as a control for each assay (gray triangle, n=3). Nonlinear regression was fitted from each biological replicate using a log(agonist) vs. response curve with variable slope (four-parameter logistic regression). Burst size and eclipse periods were calculated from this regression. For phage PAK_P4rec on strain CHA (**C**) and phage CHA_P1rec on strain PAK (**D**), the nonlinear regression failed to converge.

**Supplementary Figure 7.**
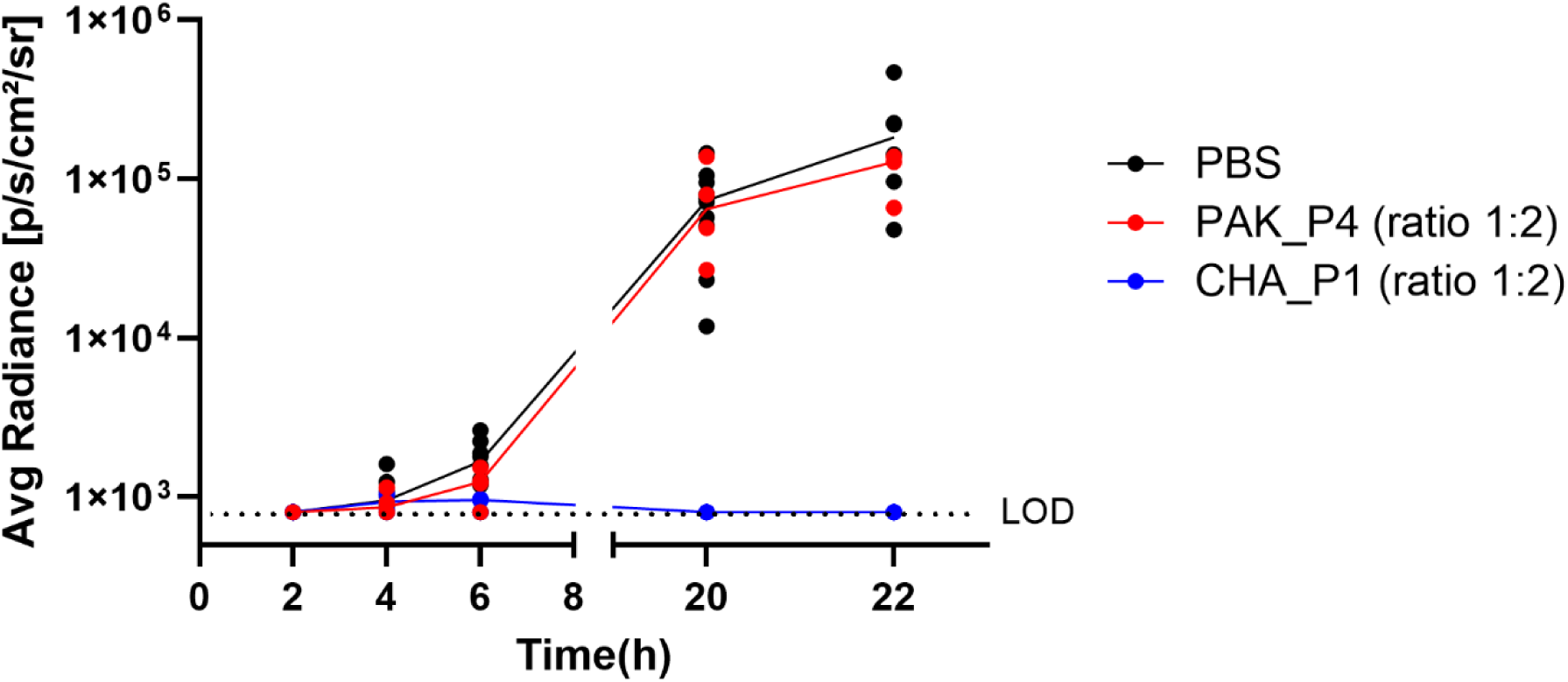
*In vivo* efficacy of phages PAK_P4 and CHA_P1 in mice infected by strain CHA. Mice were infected by strain CHA (3.10^6^ CFU) and treated with either PBS as a control (n=10), phage PAK_P4 (n=4, 1.5 10^6^ PFU), or phage CHA_P1 (n=4, 1.5 10^6^ PFU). Average radiance (p/s/cm²/sr) of the emitted light from the lung area of mice is plotted over time. The line connects the median values at each time points.

**Table S1.** Phage score of the indicated phages on *P. aeruginosa* strains PAK and CHA.

|  | **PAK_P4** |  | **PAK_P4rec** |  | **CHA_P1** |  | **CHA_P1rec** |  |
| **Ratio** | 1:100 | 1:10,000 | 1:100 | 1:10,000 | 1:100 | 1:10,000 | 1:100 | 1:10,000 |
|---|---|---|---|---|---|---|---|---|
| **PAK** | 0.78 | 0.80 | 0.77 | 0.76 | 0.27 | 0.11 | 0.47 | 0.14 |
| **CHA** | 0 | -0.02 | 0 | 0.03 | 0.77 | 0.74 | 0.76 | 0.74 |

**Table S2.**
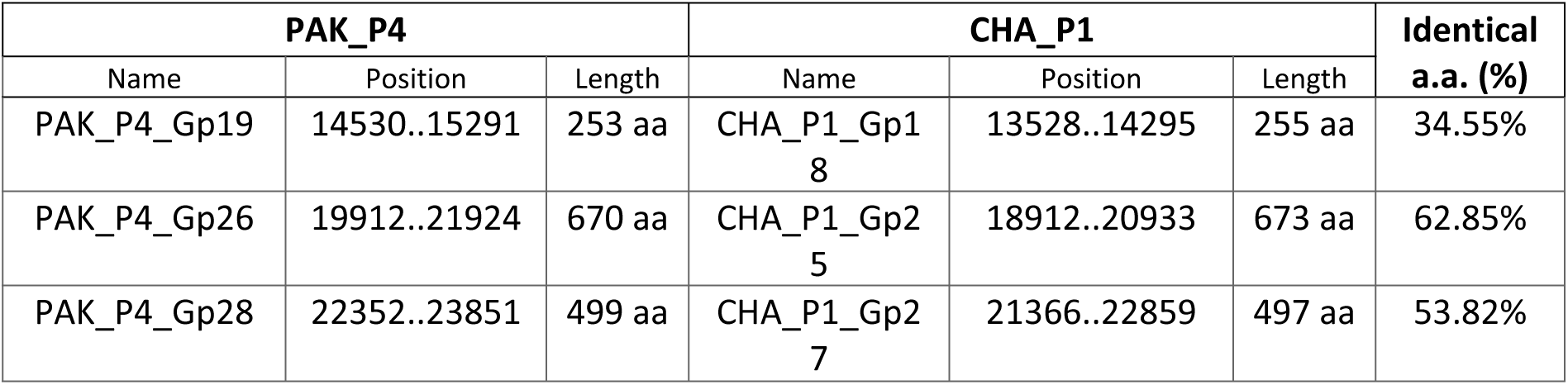
Percentage of identical amino acids between the three putative tail fibers sequences predicted from phages PAK_P4 and CHA_P1 genomes.

| **PAK_P4** |  |  | **CHA_P1** |  |  | **Identical a.a. (%)** |
| Name | Position | Length | Name | Position | Length |  |
|---|---|---|---|---|---|---|
| PAK_P4_Gp19 | 14530..15291 | 253 aa | CHA_P1_Gp18 | 13528..14295 | 255 aa | 34.55% |
| PAK_P4_Gp26 | 19912..21924 | 670 aa | CHA_P1_Gp25 | 18912..20933 | 673 aa | 62.85% |
| PAK_P4_Gp28 | 22352..23851 | 499 aa | CHA_P1_Gp27 | 21366..22859 | 497 aa | 53.82% |

**Table S3.**
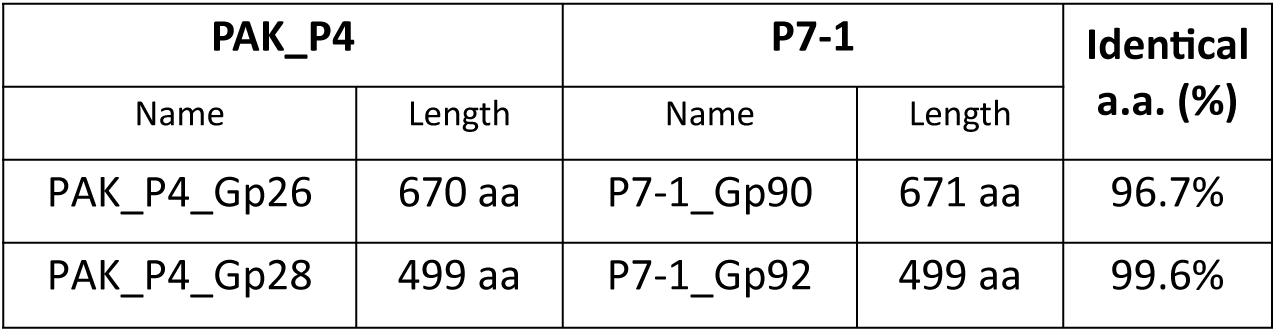
Percentage of identical amino acids between tail fibers sequences of phages PAK_P4 and P7-1.

**Table S4.**
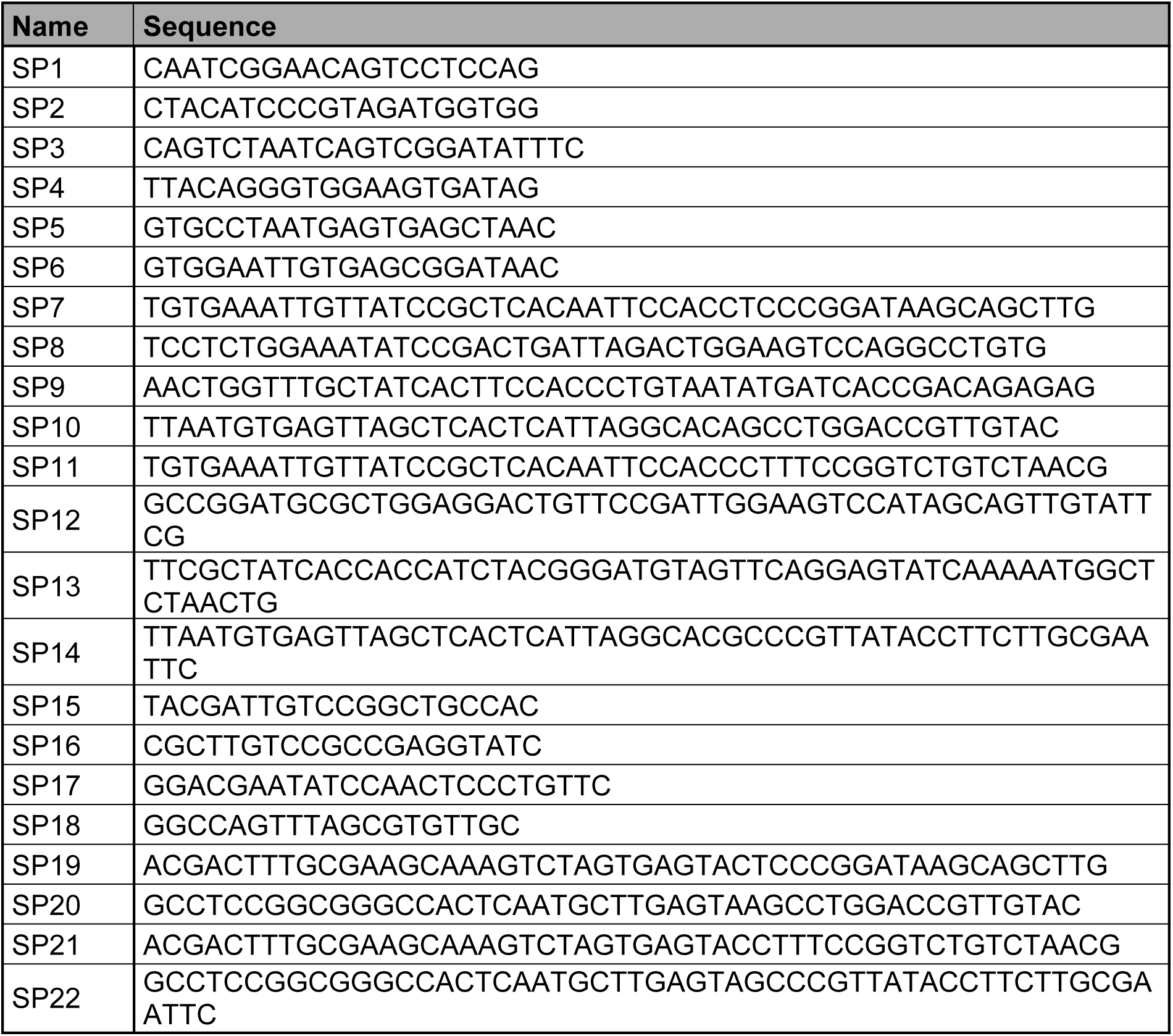
List of the primers used in this study.

## References

1. Abedon ST (2023) Bacteriophage Adsorption: Likelihood of Virion Encounter with Bacteria and Other Factors Affecting Rates. Antibiotics 12

2. Azam MW & Khan AU (2019) Updates on the pathogenicity status of *Pseudomonas aeruginosa*. Drug Discovery Today 24: 350–359

3. Bentzmann S de & Plésiat P (2011) The Pseudomonas aeruginosa opportunistic pathogen and human infections. Environmental microbiology 13 7: 1655–65

4. Bouras G, Nepal R, Houtak G, Psaltis A, Wormald P-J & Vreugde S (2022) Pharokka: a fast scalable bacteriophage annotation tool. *Bioinformatics (Oxford*, England) 39

5. Cao F, Wang X, Wang L, Li Z, Che J, Wang L, Li X, Cao Z, Zhang J, Jin L, et al (2015) Evaluation of the Efficacy of a Bacteriophage in the Treatment of Pneumonia Induced by Multidrug Resistance Klebsiella pneumoniae in Mice. BioMed Research International 2015: 752930

6. Chan BK, Stanley GL, Kortright KE, Vill AC, Modak M, Ott IM, Sun Y, Würstle S, Grun CN, Kazmierczak BI, et al (2025) Personalized inhaled bacteriophage therapy for treatment of multidrug-resistant Pseudomonas aeruginosa in cystic fibrosis. Nat Med 31: 1494–1501

7. Choi K-H & Schweizer HP (2006) mini-Tn7 insertion in bacteria with single attTn7 sites: example Pseudomonas aeruginosa. Nat Protoc 1: 153–161

8. Dąbrowska K & Abedon ST (2019) Pharmacologically Aware Phage Therapy: Pharmacodynamic and Pharmacokinetic Obstacles to Phage Antibacterial Action in Animal and Human Bodies. Microbiol Mol Biol Rev 83: e00012–19

9. Debarbieux L, Leduc D, Maura D, Morello E, Criscuolo A, Grossi O, Balloy V & Touqui L (2010) Bacteriophages can treat and prevent Pseudomonas aeruginosa lung infections. J Infect Dis 201: 1096–1104

10. Dunne M, Hupfeld M, Klumpp J & Loessner M (2018) Molecular Basis of Bacterial Host Interactions by Gram-Positive Targeting Bacteriophages. Viruses 10

11. Evseev P, Tkachenko N & Miroshnikov K (2024) Diversity of Tailed Bacteriophages Infecting Pseudomonas Aeruginosa. In 2024 IEEE International Multi- Conference on Engineering, Computer and Information Sciences (SIBIRCON) pp 261–265.

12. Garbe J, Bunk B, Rohde M & Schobert M (2011) Sequencing and characterization of Pseudomonas aeruginosa phage JG004. BMC Microbiol 11: 102

13. Garcia-Doval C & van Raaij MJ (2012) Structure of the receptor-binding carboxy- terminal domain of bacteriophage T7 tail fibers. Proceedings of the National Academy of Sciences 109: 9390–9395

14. Henry M, Bobay L-M, Chevallereau A, Saussereau E, Ceyssens P-J & Debarbieux L (2015) The Search for Therapeutic Bacteriophages Uncovers One New Subfamily and Two New Genera of Pseudomonas-Infecting Myoviridae. PLOS ONE 10: e0117163

15. Henry M, Lavigne R & Debarbieux L (2013) Predicting in vivo efficacy of therapeutic bacteriophages used to treat pulmonary infections. Antimicrob Agents Chemother 57: 5961–5968

16. Holm L (2022) Dali server: structural unification of protein families. Nucleic Acids Res 50: W210–W215

17. Høyland-Kroghsbo NM, Mærkedahl RB & Svenningsen SL (2013) A Quorum- Sensing-Induced Bacteriophage Defense Mechanism. mBio 4: 10.1128/mbio.00362-12

18. Hyman P & Abedon ST (2010) Bacteriophage host range and bacterial resistance. Adv Appl Microbiol 70: 217–248

19. Hyman P & van Raaij M (2018) Bacteriophage T4 long tail fiber domains. Biophys Rev 10: 463–471

20. Ibrahim R & Aranjani JM (2026) Bacterial defense mechanisms against bacteriophages: an evolutionary arms race. Arch Microbiol 208: 229

21. Iglesias SM, Hou C-FD, Reid J, Schauer E, Geier R, Soriaga A, Sim L, Gao L, Whitelegge J, Kyme P, et al (2024) Cryo-EM analysis of Pseudomonas phage Pa193 structural components. Commun Biol 7: 1275

22. Jeon J, Park J-H & Yong D (2019) Efficacy of bacteriophage treatment against carbapenem-resistant Acinetobacter baumannii in Galleria mellonella larvae and a mouse model of acute pneumonia. BMC Microbiol 19: 70

23. Jiang H, Li Y, Cosnier S, Yang M, Sun W & Mao C (2022) Exploring phage engineering to advance nanobiotechnology. Materials Today Nano 19: 100229

24. Jumper J, Evans R, Pritzel A, Green T, Figurnov M, Ronneberger O, Tunyasuvunakool K, Bates R, Žídek A, Potapenko A, et al (2021) Highly accurate protein structure prediction with AlphaFold. Nature 596: 583–589

25. Kakkar A, Kandwal G, Nayak T, Jaiswal LK, Srivastava A & Gupta A (2024) Engineered bacteriophages: A panacea against pathogenic and drug resistant bacteria. Heliyon 10: e34333

26. Konopacki M, Grygorcewicz B, Dołęgowska B, Kordas M & Rakoczy R (2020) PhageScore: A simple method for comparative evaluation of bacteriophages lytic activity. Biochemical Engineering Journal 161: 107652

27. Leprince A & Mahillon J (2023) Phage Adsorption to Gram-Positive Bacteria. Viruses 15

28. Li F, Bellis NF, Lokareddy RK, Hou C-FD, Yang R, Branston S, Kovach Z, Geier R, Soriaga A, Sim L, et al (2026) Structural atlas of Pakpunavirus P7-1 reveals determinants of virion stability and genome ejection. Commun Biol

29. Li F, Hou C-FD, Lokareddy RK, Yang R, Forti F, Briani F & Cingolani G (2023) High- resolution cryo-EM structure of the Pseudomonas bacteriophage E217. Nat Commun 14: 4052

30. Loeff L, Walter A, Rosalen GT & Jinek M (2025) DNA end sensing and cleavage by the Shedu anti-phage defense system. Cell 188: 721–733.e17

31. Maffei E, Shaidullina A, Burkolter M, Heyer Y, Estermann F, Druelle V, Sauer P, Willi L, Michaelis S, Hilbi H, et al (2021) Systematic exploration of Escherichia coli phage–host interactions with the BASEL phage collection. PLOS Biology 19: e3001424

32. McCallin S, Sarker SA, Sultana S, Oechslin F & Brüssow H (2018) Metagenome analysis of Russian and Georgian Pyophage cocktails and a placebo- controlled safety trial of single phage versus phage cocktail in healthy Staphylococcus aureus carriers. Environ Microbiol 20: 3278–3293

33. Meneses L, Valentová L, Santos SB, Erdmann J, Crabbé A, Plevka P, Häussler S, Pires DP, Coenye T & Azeredo J (2025) Directed evolution of phages in biofilms enhances Pseudomonas aeruginosa control through improved lipopolysaccharide recognition. Nat Commun 16: 10219

34. Moir DT, Di M, Opperman T, Schweizer HP & Bowlin TL (2007) A High-Throughput, Homogeneous, Bioluminescent Assay for Pseudomonas aeruginosa Gyrase Inhibitors and Other DNA-Damaging Agents. J Biomol Screen 12: 855–864

35. Mourosi JT, Awe AI, Guo W, Batra H, Ganesh H, Wu X & Zhu J (2022) Understanding Bacteriophage Tail Fiber Interaction with Host Surface Receptor: The Key “Blueprint” for Reprogramming Phage Host Range. International Journal of Molecular Sciences 23

36. Müller DM, Pourtois JD, Kim MK, Targ B, Burgener EB, Milla C, Hajfathalian M, Selvakumar H, Berry J, Hopkins M, et al (2026) Bacterial Receptors but Not Anti-Phage Defense Mechanisms Determine Host Range for a Pair of Pseudomonas aeruginosa Lytic Phages. doi:10.1101/2024.04.30.591980 [PREPRINT]

37. Néron B, Denise R, Coluzzi C, Touchon M, Rocha EPC & Abby SS (2023) MacSyFinder v2: Improved modelling and search engine to identify molecular systems in genomes. Peer Community Journal 3

38. Peng H, Chen IA & Qimron U (2025) Engineering Phages to Fight Multidrug- Resistant Bacteria. Chem Rev 125: 933–971

39. Pirnay J-P, Djebara S, Steurs G, Griselain J, Cochez C, De Soir S, Glonti T, Spiessens A, Vanden Berghe E, Green S, et al (2024) Personalized bacteriophage therapy outcomes for 100 consecutive cases: a multicentre, multinational, retrospective observational study. Nat Microbiol 9: 1434–1453

40. Qin S, Xiao W, Zhou C, Pu Q, Deng X, Lan L, Liang H, Song X & Wu M (2022) Pseudomonas aeruginosa: pathogenesis, virulence factors, antibiotic resistance, interaction with host, technology advances and emerging therapeutics. Signal Transduction and Targeted Therapy 7

41. Rakhuba DV, Kolomiets EI, Dey ES & Novik GI (2010) Bacteriophage receptors, mechanisms of phage adsorption and penetration into host cell. Pol J Microbiol 59: 145–155

42. Ramirez-Chamorro L, Boulanger P & Rossier O (2021) Strategies for Bacteriophage T5 Mutagenesis: Expanding the Toolbox for Phage Genome Engineering. Front Microbiol 12: 667332

43. Rodriguez-Gonzalez RA, Balacheff Q, Debarbieux L, Marchi J & Weitz JS (2024) Metapopulation model of phage therapy of an acute Pseudomonas aeruginosa lung infection. mSystems 9: e0017124

44. Sousa JAM de & Rocha EPC (2019) Environmental structure drives resistance to phages and antibiotics during phage therapy and to invading lysogens during colonisation. Sci Rep 9: 3149

45. Storms ZJ, Arsenault E, Sauvageau D & Cooper DG (2010) Bacteriophage adsorption efficiency and its effect on amplification. Bioprocess Biosyst Eng 33: 823–831

46. Storms ZJ & Sauvageau D (2015) Modeling tailed bacteriophage adsorption: Insight into mechanisms. Virology 485: 355–362

47. Storms ZJ, Smith L, Sauvageau D & Cooper DG (2012) Modeling bacteriophage attachment using adsorption efficiency. Biochemical Engineering Journal 64: 22–29

48. Tesson F, Hervé A, Mordret E, Touchon M, d’Humières C, Cury J & Bernheim A (2022) Systematic and quantitative view of the antiviral arsenal of prokaryotes. Nat Commun 13: 2561

49. Tesson F, Planel R, Egorov A, Georjon H, Vaysset H, Brancotte B, Néron B, Mordret E, Atkinson G, Bernheim A, et al (2024) A Comprehensive Resource for Exploring Antiphage Defense: DefenseFinder Webservice, Wiki and Databases. 2024.01.25.577194 doi:10.1101/2024.01.25.577194 [PREPRINT]

50. Toussaint B, Delicattree I & Vignais PM (1993) Pseudomonas aeruginosa Contains an IHF-like Protein That Binds to the algD Promoter. Biochemical and Biophysical Research Communications 196: 416–421

51. Wang H, Yang Y, Xu Y, Chen Y, Zhang W, Liu T, Chen G & Wang K (2024) Phage- based delivery systems: engineering, applications, and challenges in nanomedicines. J Nanobiotechnol 22: 365

52. Waters EM, Neill DR, Kaman B, Sahota JS, Clokie M, Winstanley C & Kadioglu A (2017) Phage therapy is highly effective against chronic lung infections with Pseudomonas aeruginosa. Thorax 72: 666–667

53. Zalewska A, Jurczak-Kurek A, Kwiatek M, Myung H & Górniak M (2025) Insights into the molecular determinants of host specificity in Pseudomonas aeruginosa- infecting phages: a structural and functional analysis of tail fibre proteins. BMC Biol 23: 342

54. Zborowsky S, Seurat J, Balacheff Q, Ecomard S, Mulet C, Minh CNN, Titécat M, Evrard E, Rodriguez-Gonzalez RA, Marchi J, et al (2025) Macrophage- induced reduction of bacteriophage density limits the efficacy of in vivo pulmonary phage therapy. Nat Commun 16: 5725

